# Reliable 3-D Head Pose from Multi-View Keypoint Detections

**DOI:** 10.64898/2026.12.22.776288

**Authors:** Nathaniel T. Nyema, Evgueniy V. Lubenov, Athanassios G Siapas

## Abstract

Many problems in computer vision require accurate estimates of the 3-D position and orientation (pose) of a rigid body. In neuroscience, one rigid body of particular importance is the animal’s head. Keypoint detection frameworks such as DeepLabCut have made it routine to track pixel coordinates of body parts in videos of freely moving animals, but head pose is typically derived by computing angles between pairs of 3-D keypoint detections. This approach is vulnerable to temporal and geometric inconsistencies in keypoint detections, especially under occlusion, and provides no principled measure of uncertainty. We introduce the Ensemble Iterative Multiplicative Extended Kalman Smoother (EiMEKS), which estimates 6-degrees of freedom rigid-body pose directly from multi-view 2-D keypoint detections by explicitly modeling rigid-body dynamics. Applied to head pose on the Rat 7M dataset, EiMEKS matched or exceeded existing pipelines with six cameras, outperformed them as cameras were removed, and an uncertainty metric based on the posterior covariance correctly identified accurate estimates. In separate datasets with two cameras, EiMEKS was also the most accurate method under frequent occlusions, benefited from head-mounted accelerometer measurements, and extended to anatomical keypoints in an unimplanted animal. A Python implementation is provided for integration into existing tracking pipelines.

## Introduction

Recent advances in computer vision have transformed behavioral neuroscience by enabling automated tracking of arbitrary keypoints in videos of freely moving animals^1–3^. These tools represent significant progress toward the long-standing goal of robust, markerless quantification of animal behavior. However, the pixel coordinates of tracked keypoints are rarely of direct scientific interest, and additional tools are typically required to transform the outputs of frameworks such as DeepLabCut and SLEAP into quantities that can be related to neural activity. One important example is the 3-D pose (position and orientation) of the head. Head pose determines what an animal can see, allowing researchers to infer the sensory cues available during unrestrained movement. The position and orientation (attitude) of the head are also the canonical behavioral correlates of place cells and head direction cells, which have been studied extensively in the hippocampal formation^4,5^.

Head pose in freely moving animals has traditionally been measured by tracking head-mounted LEDs^6–10^. These LEDs are commonly identified in video frames by thresholding pixel brightness or color. This approach requires controlled lighting and is susceptible to reflections and occlusions. Deep learning–based keypoint detectors relax many of these constraints^11^, and they can dispense with markers altogether by tracking anatomical keypoints instead^12^. These applications, however, have largely been limited to 2-D. Yet many behaviors of potential interest, including rearing, head tilts during exploration, and orienting movements, involve translation and rotation of the head in all three dimensions^7,13–16^.

The most direct strategy for obtaining 3-D head pose is to first estimate the 3-D positions of keypoints on the head and then derive pose from these positions in each frame. 3-D coordinates may be obtained by triangulating 2-D keypoint detections^17,18^ or using 3-D keypoint detectors ^1,19^. Head pose can be subsequently estimated by computing individual angles, such as pitch or roll, from vectors between pairs of tracked keypoints^19^, or more rigorously by aligning a rigid body model of the keypoints using the Kabsch algorithm^20^. The weakness of this approach is that the geometry of the head plays no role in estimating the keypoints themselves, so errors in individual keypoints propagate directly into the pose estimate.

Such errors are common, because most keypoint detectors process each frame, and often each camera view, independently (although see Aharon et al. 2026^21^ and Biderman et al. 2024^22^). Post-processing tools such as Anipose^17^, the linear multi-camera variant of the Ensemble Kalman Smoother (EKS)^22^ and its non-linear “multi-view” extension (mvEKS)^21^ mitigate these errors by imposing temporal and geometric constraints on the keypoint trajectories. However, none of these tools models the dynamics of the head as a rigid body, so an occluded or misdetected keypoint cannot be recovered by leveraging the inferred motion of the head and its fixed geometric relation to the keypoint. This limitation is most consequential when few cameras observe the head, as is common in practice. Moreover, these tools provide no measure of uncertainty for the derived pose, leaving no principled way to screen unreliable estimates before downstream analyses.

An alternative is to estimate pose directly, treating keypoint detections as noisy measurements of a latent pose with associated dynamics. State-space models of this kind have been developed for full-body kinematics^23–25^, but they are tailored to specific species and experimental setups and are not distributed as general-purpose tools for post-processing the output of common keypoint detectors. Here we apply this approach to the head and introduce the Ensemble Iterative Multiplicative Extended Kalman Smoother (EiMEKS). The latent state of EiMEKS is the 6-degrees of freedom (DOF) pose (position and orientation) of the head, and its observations are the 2-D pixel coordinates of keypoints detected from each camera. Because the space of 3D orientations possesses a curved geometry that cannot be modeled as a traditional vector space, EiMEKS builds on the multiplicative extended Kalman filter (MEKF) developed in aerospace and robotics^26,27^, which represents attitude with a unit quaternion and a local error state. Since the rigid head model is built into the observation model, every detection in every view informs the full pose, including keypoints visible in only a single camera. Importantly, the smoother returns a posterior covariance from which we derive a confidence score for every estimated pose. EiMEKS extends the EKS, by using the variance across an ensemble of keypoint detectors as a dynamic data-driven estimate of measurement noise^22^. We also describe a single keypoint detector variant (iMEKS) that avoids the computational cost of ensemble inference. Finally, because the state is the pose of the head itself, both EiMEKS and iMEKS naturally accommodate measurements from head-mounted inertial sensors, which are already present in many neural recording setups.

We evaluate EiMEKS and iMEKS on three datasets that span a range of visibility conditions and keypoint types. On the Rat 7M dataset^1,28^, where six cameras observe the head and motion capture provides ground truth, all methods except the EKS-based pipeline produce comparable mean errors. EiMEKS and iMEKS, however, also provide confidence scores that reliably identify accurate pose estimates (ROC AUC ≈ 0.9), and on frames that EiMEKS rates as confident, it is more accurate than every other method wherever their estimates disagree. As cameras are removed, EiMEKS produces lower attitude and position errors than the reference methods. In a two-camera dataset with frequent keypoint occlusions, the ensemble EiMEKS variants were the most accurate methods on frames where methods disagreed, and incorporating accelerometer measurements further improved estimates on these frames. Finally, in an unimplanted animal tracked using anatomical keypoints alone, EiMEKS clearly outperformed the EKS-based pipeline and matched or exceeded Anipose and mvEKS, demonstrating that the approach extends to fully markerless head pose estimation.

## Results

In the following sections, we will first outline the general formulation of EiMEKS as well as our approach to accelerometer integration. We then benchmark multiple EiMEKS variants against existing approaches on the publicly available Rat 7M dataset as well as several datasets we collected.

### A multiplicative error-state smoother for head pose

Here we consider the state space defined by the position (*p*), linear velocity (*v*), attitude (*q*), and angular velocity (*ω*) of the head, where *p, v, ω* ∈ ℝ^3^ and *q* ∈ ℍ_1_ is a unit quaternion. Quaternions are preferred in this application as they offer an efficient and singularity-free representation of *SO*(3), the Lie group corresponding to the set of all rotations about the origin in 3-D Euclidean space. Importantly, since *q* is not a real vector subject to additive Gaussian noise, it cannot be estimated using a standard extended Kalman filter (EKF). This is because if *q* is treated as a vector 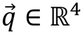, the update step of the EKF produces estimates where 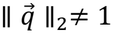 and therefore do not represent valid attitudes. One solution to this problem is to choose a different attitude representation (e.g. Euler angles or rotation vectors). However, there are no parameterizations of *SO*(3) for which vector addition is universally equivalent to rotation composition, the group operation. As a result, even if the filter updates were to produce valid attitudes, the additive Gaussian process noise assumed by the filter would be inconsistent with the true attitude noise distribution. This inconsistency ultimately produces inaccurate interpolations of attitude estimates. The Multiplicative Extended Kalman Filter (MEKF) addresses this issue by using an error-state formulation for both *q* and *ω*. Specifically, we relate the true quantities *q* and *ω* to their respective nominal values *q*_*n*_ ∈ ℍ_1_ and *ω*_*n*_ ∈ ℝ^3^ via error states *δθ, δω* ∈ ℝ^3^ by

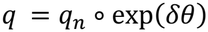

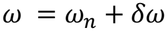

The operator ∘ denotes quaternion multiplication, while exp: ℝ^3^ ↦ ℍ_1_ maps a rotation vector to its equivalent unit quaternion (see Methods for details). Consistent with the MEKF, *δθ* and *δω* are estimated as proxies for *q* and *ω*. For simplicity, *p* and *v* are estimated directly in the standard EKF manner. The complete state vector to be estimated is therefore *x* = [*p*^T^ *v*^T^ *δθ*^T^ *δω*^T^]^T^. Since quaternion multiplication is equivalent to rotation composition, these equations ensure that *q* always represents a valid attitude. Furthermore, for ∥ *δθ* ∥≪ 1, vector addition is in fact equivalent to rotation composition, such that additive Gaussian process noise is an appropriate model. The MEKF enforces this condition by absorbing the error states into the nominal states after every filter update, re-centering the posterior estimates of the error at 0. The estimation procedure for *x* otherwise follows the standard EKF recursions, except that each measurement update is refined through iterative linearization, as in the iterative Extended Kalman Filter (iEKF)^29^, and the forward pass is followed by the Rauch–Tung–Striebel (RTS) smoother recursions^30,31^ that incorporate information from future time points.

### Pixel and inertial measurement models

In EiMEKS, pose estimates are updated iteratively by comparing measurements to the distribution expected given the current state together with the process and observation models (Fig. 1; see Methods for details). In practice, the measurements are a concatenation of pixel coordinate estimates of each relevant keypoint for each camera view. For a single network variant of EiMEKS (iMEKS), each pixel coordinate estimate is simply the output of the network. The associated measurement noise covariance is set according to the network’s mean squared error for the corresponding keypoint estimated on held-out data. For the ensemble variant (EiMEKS), each estimate is the mean or median of the predictions from a collection of independently trained networks. The associated measurement noise covariance is set according to the ensemble variance^22^.

**Figure 1:**
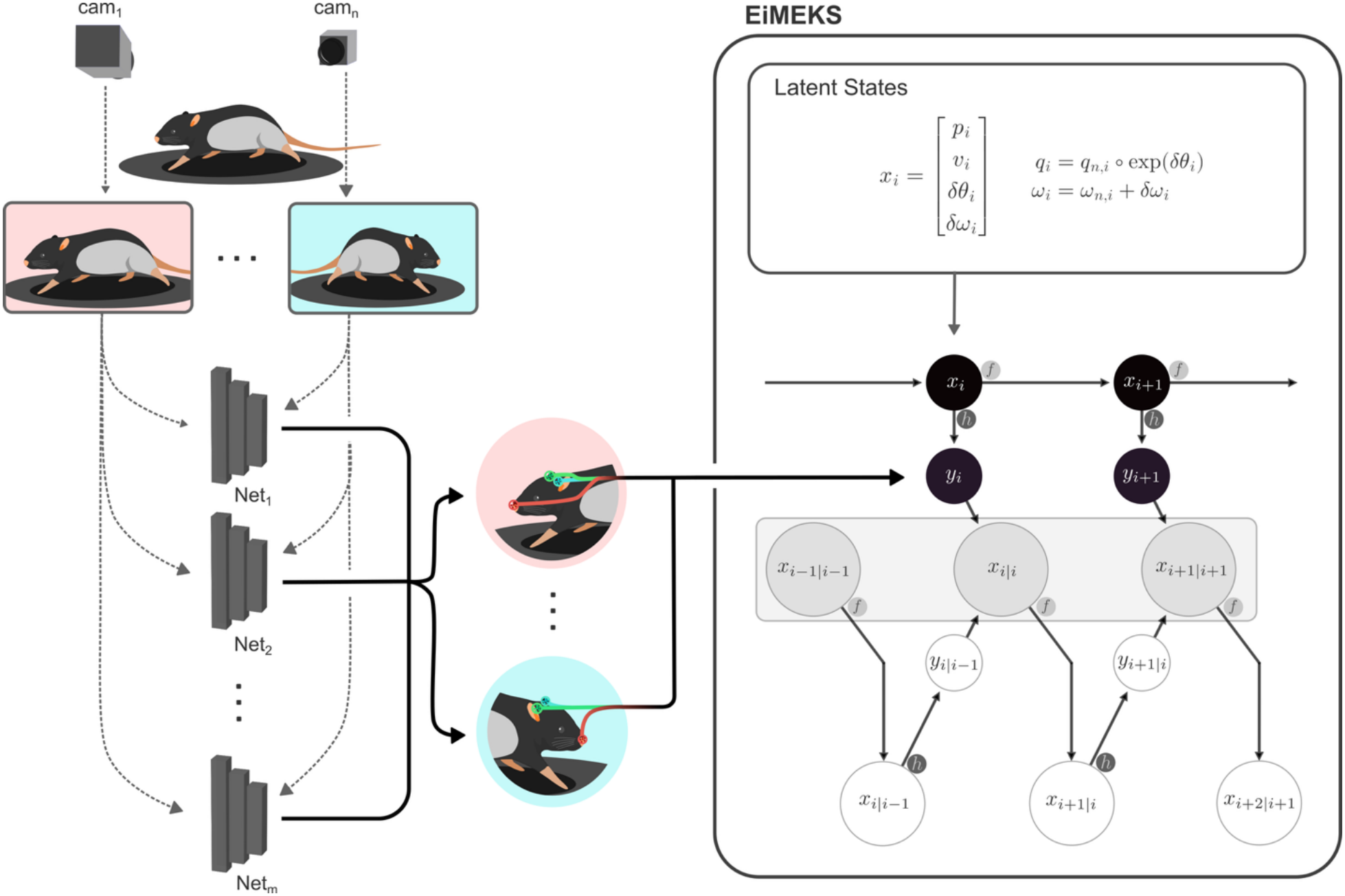
Schematic of the EiMEKS workflow. Videos are first collected with a synchronized collection of *n* cameras. Frames from each video are then processed independently by an ensemble of *m* 2-D keypoint detection networks. The ensemble median (or mean) estimates for each keypoint across views are then passed as observation to EiMEKS along with the associated measurement uncertainty quantified by the ensemble variance. EiMEKS then updates its latent state representing the position (*p*), attitude (*q*), linear (*v*) and angular (*ω*) velocities of the rigid body and ultimately returns the approximate posterior distribution over the full 3-D rigid body pose for each time step 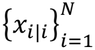 for all *N* synchronized video frames.

In addition to pixel measurements, EiMEKS naturally accommodates inertial measurements from sensors rigidly mounted to the head. Under quasi-static conditions, accelerometer readings provide information about the direction of gravitational acceleration in the sensor frame. We therefore incorporate low-pass filtered accelerometer measurements as an additional observation, supplying complementary information about head attitude. These inertial observations are particularly informative during periods of visual uncertainty, such as occlusions or rapid motion, and can substantially improve attitude estimation, especially in experimental settings where head-mounted hardware is already required (e.g. neural recordings).

### EiMEKS matches or outperforms existing pipelines when the head is well observed

We benchmarked both the non-ensemble and ensemble variants of EiMEKS on the publicly available Rat 7M dataset^1,28^. Rat 7M contains 10.6 hours of multi-view video spread across seven recording sessions with five different rats, each equipped with reflective tags that were simultaneously tracked with a motion capture (mocap) system (Fig. 2a). For each rat, three of the reflective tags were rigidly mounted to the head via an L-shaped bracket. Mocap data from the first 30 minutes of all videos in the dataset were used to generate labels that an ensemble of five Resnet-50 based networks was trained on using DeepLabCut. The remainder of all videos were processed using the network ensemble and the pose estimates derived by applying both iMEKS and EiMEKS to the resulting 2-D keypoint trajectories were evaluated against the poses derived from the mocap ground truth (see Methods) (Fig. 2b-e; Video S1).

**Figure 2:**
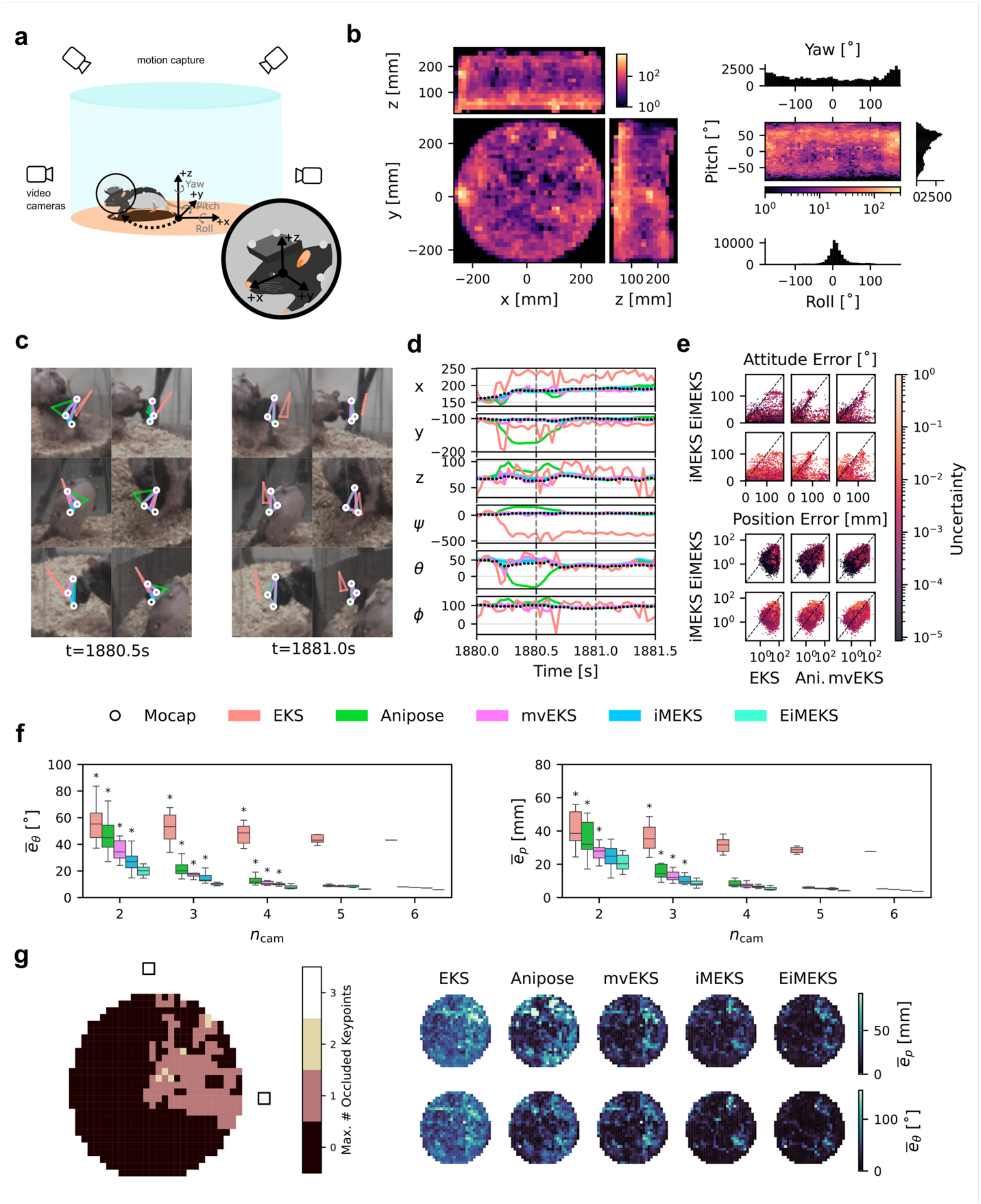
Comparison of EiMEKS to other methods on Rat 7M. **a**, The Rat 7M dataset contains videos from six camera views of a rat equipped with reflective markers that were simultaneously tracked with a motion capture (mocap) system. The mocap coordinates of the three markers rigidly mounted to the head were used to compute the ground truth pose (translation and rotation) of the head reference frame (inset) relative to the world reference frame (axes shown in black), by fitting a rigid body model with the Kabsch algorithm (see Methods). **b**, Distributions of ground truth head positions (left) and orientations (attitudes; right), for an example recording. **c**, Detections of the three head-mounted markers from an ensemble of DeepLabCut networks were processed with the ensemble and single-network variants of EiMEKS (EiMEKS and iMEKS, respectively) to estimate head pose. For comparison, frame-wise pose estimates were also obtained by fitting the rigid body model to 3-D marker coordinates derived with Anipose, or with mvEKS or the multi-camera EKS followed by DLT triangulation, all run on the same DeepLabCut outputs (see Methods). Pose estimates from all methods are superimposed on two example frames. **d**, Example traces of pose estimates from all methods (color legend as in panel **f**) and ground truth (black interrupted line). Position is expressed in mm; yaw (*ψ*), pitch (*θ*) and roll (*ϕ*) are expressed in degrees. For EiMEKS and iMEKS, lines show posterior means and shaded regions show 95% credible intervals. Vertical lines indicate the frames shown in **c.** Except for EKS, all methods agree closely on most frames. **e**, Frame-wise attitude (top) and position (bottom) errors of EiMEKS and iMEKS plotted against those of each other method for the same recording. Points below the diagonal indicate frames where EiMEKS or iMEKS had lower error; this is the case for most attitude estimates across methods and most position estimates in comparisons with EKS. **f**, Mean position (left) and attitude (right) errors as a function of the number of cameras used for estimation (*n*_*cam*_) for the same recording. All methods were run on every subset of at least two cameras; subsets lacking ground truth labels were excluded. Box plots summarize the distribution of mean errors for each method and camera count. Stars mark methods with significantly higher error than EiMEKS at a given camera count (two-sided Wilcoxon signed-rank test on log mean errors paired by camera subsets, Holm-corrected within each panel, p < 0.05; see Supplementary Table 1). No test was performed for *n*_*cam*_=6, which comprises a single camera subset. **g**, Left: Maximum number of occluded keypoints per spatial location for an example two-camera subset (camera positions shown as squares, indicating direction only and not to scale). A marker was considered occluded in a camera if the ray from the camera’s optical center to the marker intersected a box whose top face spans the three head markers (see Methods). In the upper-right quadrant of the environment, several bins contain poses in which two or more markers could not be triangulated. Right: Mean position (top) and orientation (bottom) errors of each method within each spatial bin, for the same camera subset. Only frames in which all methods produced an estimate were included.

For comparison, we also consider three additional algorithms for head pose estimation, each based on a relevant existing tool in the literature. Specifically, we consider pipelines based on Anipose^17^, the linear multi-camera Ensemble Kalman Smoother (EKS)^22^, and the non-linear multi-view Ensemble Kalman Smoother (mvEKS)^21^. Anipose and mvEKS both produce smoothed 3-D keypoint trajectories that were submitted to the Kabsch algorithm to obtain frame-wise head pose estimates. EKS produces smoothed 2-D keypoint trajectories which were triangulated via Direct Linear Transform (DLT) before submitting to the Kabsch algorithm.

We first evaluated the accuracy of each method by computing its mean position and attitude error over each of the 7 recordings in Rat 7M. EKS produced the largest errors (Friedman test, position: Q = 21.943, p <0.001; attitude: Q = 21.829, p < 0.001; Nemenyi post hoc tests, Fig. S2a). The remaining methods performed comparably, although only mvEKS and EiMEKS significantly outperformed EKS. Unlike the other methods, EiMEKS and iMEKS also provide a confidence score for every pose estimate, defined as the smaller of the posterior probabilities that the position and attitude errors fall within 10 mm and 30°, respectively (see Methods). These scores give users a principled way to screen unreliable estimates before downstream analyses, and they reliably identified accurate frames (EiMEKS: ROC AUC = 0.911, PR AUC = 0.975, prevalence = 0.831; iMEKS: ROC AUC = 0.908, PR AUC = 0.939, prevalence = 0.641; Fig. S1).

Screening with these scores also makes it possible to ask how the other methods perform on frames where EiMEKS estimates can be trusted. Because all methods except EKS agree closely on most frames with six cameras (Fig. S2a), we focused on frames where each pair of methods disagreed by more than 30 mm in position or 45° in attitude, considering only frames that were reliably estimated (confidence score > 0.95) by each EiMEKS variant in the pair. On these frames, both iMEKS and EiMEKS produced significantly lower position and attitude errors than every other method (Fig. S2b), indicating that there are several frames on which the other methods fail that the EiMEKS variants estimate both correctly and with high confidence.

### EiMEKS maintains accurate estimates with fewer cameras

With six camera views per recording, the poses in the Rat 7M dataset are particularly well observed. In practice, performing experiments with that many cameras is costly as it significantly increases the size of datasets which may already be large from neural recordings. Furthermore, additional cameras increase the time required for 2-D keypoint detection, especially for algorithms that rely on inference from an ensemble of networks. We therefore assessed the performance of each method as a function of the number of available cameras, using the example recording shown in Fig. 2b–d (Video S2). Mean attitude errors of EiMEKS were significantly lower than those of EKS, Anipose and mvEKS for all *n*_*cam*_≤4, and mean position errors for all *n*_*cam*_≤3 (Fig. 2f; Supplementary Table 1). On frames of disagreement, both EiMEKS and iMEKS produced significantly lower position and attitude errors than EKS, Anipose and mvEKS at every camera count. EiMEKS also produced significantly lower position and attitude errors than iMEKS for *n*_*cam*_≤4, and lower position errors at *n*_*cam*_≤5 (Fig. S3).

To examine where these differences arise, we mapped errors across the environment for a two-camera subset (Fig. 2g). With this camera placement, several regions of the environment, particularly the upper-right quadrant, contained poses in which two or more head markers could not be triangulated. All methods showed elevated position and attitude errors in these regions; however, for EiMEKS these errors remained relatively low despite occlusions. Thus, while most methods may perform equivalently in particularly well observed regimes, there are clear advantages to EiMEKS in regimes where occlusions may be of concern. This is consistent with its ability to use detections from a single camera and to constrain occluded markers through the rigid-body model.

### Inertial measurements refine EiMEKS estimates under occlusion

Another advantage of EiMEKS is the potential to improve pose estimates by integrating measurements from additional sensors, such as an accelerometer. The Rat 7M dataset does not include any inertial measurements, precluding an assessment of any benefits this may provide. Thus, we collected an additional benchmark dataset consisting of multiple synchronized videos from a pair of cameras viewing a rat navigating a T-maze and an open field (Fig. 3a,d). This animal carried an implant supporting a bracket equipped with three LEDs and an inertial measurement unit (IMU). Pixel coordinates of all three LEDs were estimated in every video frame using an ensemble of five ResNet-50–based networks trained using DeepLabCut.

**Figure 3:**
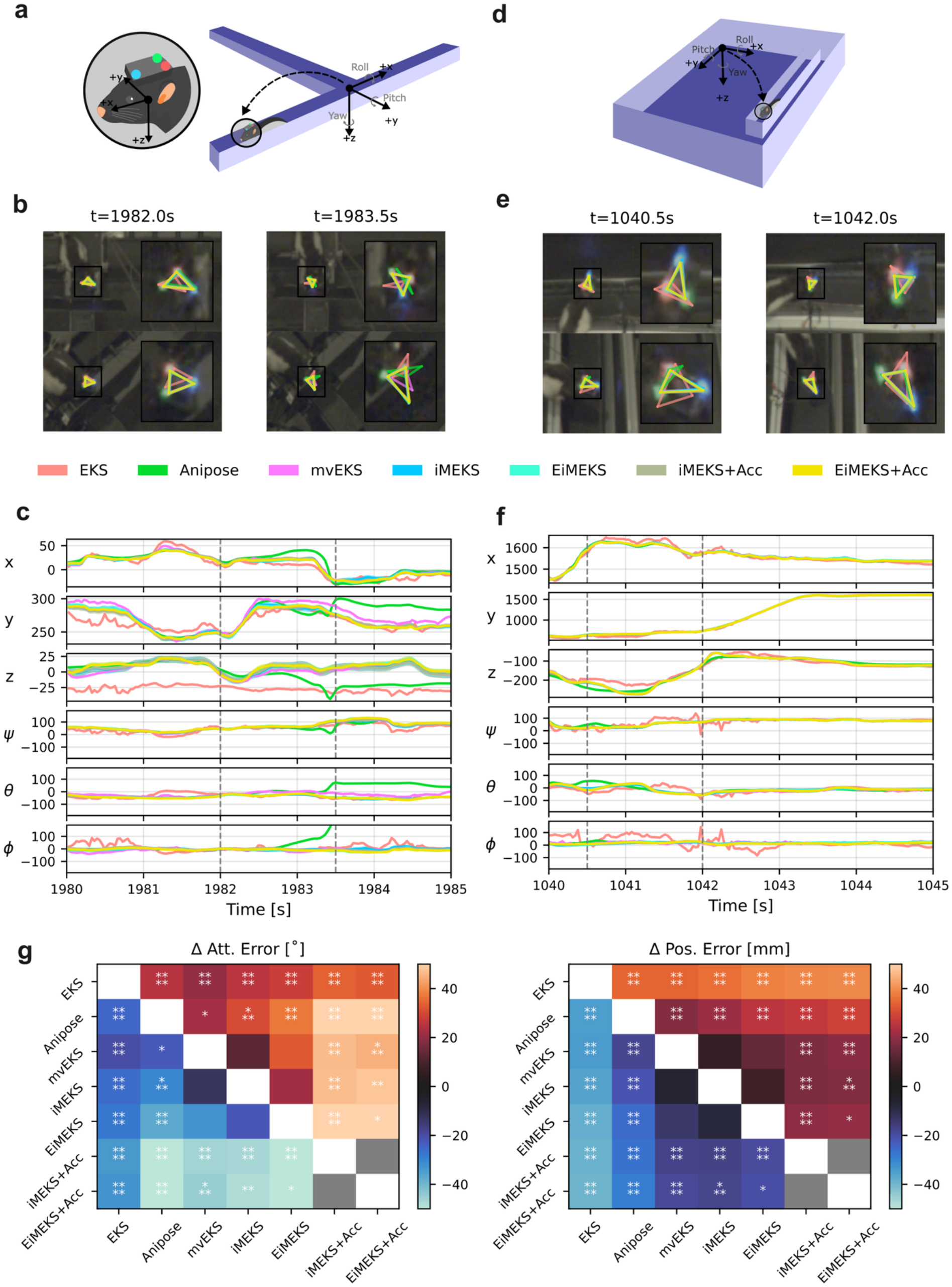
Example of marker-based pose estimation by EiMEKS. Videos from pairs of synchronized cameras were used to track the position and attitude of a rat’s head while the animal was running on a T-maze (**a**) and a linear track placed on an open field (**d**). The rat was equipped with a head-mounted accelerometer and three LEDs that were detected using DeepLabCut. The schematic shows the location and orientation of the world reference frame (WRF). Pose describes the translation and rotation of the head reference frame (inset) relative to the WRF. **b**, Raw video frames from two time points in a T-maze dataset show LED locations while magnified insets compare LED locations inferred by different algorithms. The results of four variants of EiMEKS are shown: video only single network (iMEKS), video only ensemble of networks (EiMEKS), and corresponding versions incorporating an accelerometer (iMEKS+Acc and EiMEKS+Acc). Results derived from the same set of reference tools as in Fig. 2 are also depicted. Notice that in the first example frame of the T-maze dataset, all methods except EKS are in agreement, while in the second frame, Anipose, EKS and mvEKS fail to track the pitch of the head as the blue LED becomes occluded on the side-looking camera. Similar examples are depicted on the open field in **e**. Example traces of pose estimates produced by all algorithms for the same T-maze dataset are shown in **c** while corresponding traces for the open field dataset are shown in **f**. For EiMEKS variants, lines represent the posterior means while the shaded regions represent 95% credible intervals. The gray dashed lines indicate the time points of the frames displayed in **b** and **d**. Notice that the estimates from Anipose remain in an erroneous pitched up attitude for several seconds through the occlusion. **g**, Head-to-head algorithm comparisons on frames with significant disagreement (distance: 30 mm; angles: 45°). Heatmap cells show the median paired difference in attitude (left) and position (right) error between the row and column methods (row minus column); negative values (blue) indicate lower error for the row method. Cells with fewer than 10 frames are colored gray. Asterisks indicate the significance of a signed-rank test after Bonferroni correction for all 21 comparisons for attitude and position errors respectively (see Supplemental Table 3 for corresponding per-cell frame counts). *p < 0.05, **p < 0.01, ***p < 0.001, ****p < 0.0001. Notice that EiMEKS+Acc outperforms all profiled methods on both attitude and position estimation.

Notably, these datasets contained several instances in which one or more LEDs were occluded in the side-view camera (Fig. 3b,e). In such cases, we observed substantial qualitative discrepancies between methods, with Anipose, the EKS and the mvEKS often producing unstable or implausible pose estimates, while EiMEKS variants appeared stable (Videos S3-S4). To systematically characterize these differences, we first quantified pairwise disagreement in position and attitude estimates across all algorithms. Consistent with Rat 7M, EKS estimates frequently differed substantially from those of the other methods (Fig. S4a-b). Specifically, the median frame-wise angular difference between EKS estimates and those of any other method was 27.46 ± 2.63°, while the median positional difference was 23.92 ± 2.29 mm (mean ± s.d. of frame-wise medians across pairwise method comparisons). In contrast, across all remaining methods the median frame-wise disagreement was 8.22 ± 2.06° for attitude estimates and 4.19 ± 1.34 mm for position estimates, indicating that the remaining methods were frequently in close agreement.

We next asked which methods were more accurate during periods of disagreement. We identified 348 frames, separated by more than 5 s, in which the estimates of at least two methods differed by more than 30 mm in position or 45° in attitude, considering only frames with confidence scores above 0.95 (Fig. S4b). For these frames, we obtained ground-truth poses by manual labeling (see Methods). Consistent with the results on Rat 7M, EKS produced the largest position and attitude errors relative to the manually labeled poses (Friedman test, attitude: Q=986.194, p<0.0001; position: Q=1208.883, p<0.0001; Nemenyi post hoc tests, Supplementary Table 2; Fig. S4c), likely reflecting the limits of its linear approximation to the observation model. EiMEKS with accelerometer integration significantly outperformed all other methods in both position and attitude (Supplementary Table 2; Fig. S4c). Even without the accelerometer, EiMEKS outperformed every other method that relied on pixel measurements alone. The accelerometer had a larger effect on the single-network variant. Without it, iMEKS significantly outperformed EKS in both position and attitude, Anipose in position only, and was itself significantly outperformed by mvEKS in position. With it, iMEKS performed comparably to the ensemble: it outperformed all methods other than EiMEKS with accelerometer integration and EiMEKS without accelerometer integration on position. Thus, accelerometer integration allowed a single network to match or exceed the accuracy of the full ensemble without it.

Many of the frames considered thus far, however, are ones in which all methods except EKS produced approximately correct estimates. We therefore also compared each pair of methods specifically on frames where their estimates disagreed (Fig. 3g). In this analysis, iMEKS and EiMEKS, both with accelerometer integration, produced significantly lower position and attitude errors than every other method, indicating that where their estimates differ from those of other methods, they are more accurate. Together, these results show that accelerometer measurements, which constrain pitch and roll regardless of what the cameras see, improve pose estimates under occlusion, and can partly offset the cost of running a network ensemble.

### Head pose estimation from anatomical keypoints in an unimplanted animal

Our analyses of both Rat 7M and the LED tracking dataset ultimately leveraged DeepLabCut to perform marker-based keypoint detection. However, the primary motivation for markerless tracking tools like DeepLabCut is to enable behavior quantification without implanted hardware. In practice, estimating head pose using anatomically defined keypoints introduces non-trivial complications not captured in the presently evaluated datasets. In particular, keypoint detections will be noisier, in part due to less consistent labeling. The rigid body assumption is also challenged in this regime by landmarks that are not exactly rigidly coupled to one another. Therefore, we further evaluated the performance of EiMEKS in a separate dataset with an unimplanted animal, where head pose was inferred from detections of the nose, ears, and neck. For this dataset, we imaged an *Octodon degu* navigating an open field.

We evaluated both non-ensemble and ensemble variants of EiMEKS on this dataset and compared their outputs against poses derived from EKS, Anipose and mvEKS. In order to run EiMEKS in this setting, we approximated a rigid body model of the head directly from data (Fig. 4a; See Methods for details). In contrast to the LED-based dataset, we observed substantially greater and more regular disagreement across methods (Fig. S5). Qualitative inspection of representative frames (Fig. 4b) and example videos (Video S5) suggests that EiMEKS produces the most stable and anatomically plausible pose estimates on this dataset. To quantitatively validate this observation, we constructed ground truth labels following the same procedure used for the LED-based dataset. Specifically, we identified 113 unique high-confidence frames (i.e. confidence >0.95 for both EiMEKS and iMEKS [Fig. S5] and temporally separated by at least 5 seconds) in which any pair of algorithms disagreed on either head position or attitude given the aforementioned thresholds. Consistent with the results from other datasets, EKS produced the largest position and attitude errors on these frames (Friedman test, position: Q = 120.857, p < 0.0001; attitude: Q = 41.819, p < 0.0001; Supplemental Table 4; Fig. 4d). Of the remaining methods, EiMEKS significantly outperformed mvEKS but not Anipose on attitude estimation, and significantly outperformed Anipose but not mvEKS on position estimation (Fig. 4d). iMEKS, conversely, only outperformed the linear EKS in this regime. Thus, EiMEKS outperforms the linear EKS and performs at least as well as Anipose and the mvEKS in markerless tracking settings. The gap between EiMEKS and iMEKS is consistent with ensemble variance being most informative when detections are noisy, as they are for anatomical landmarks.

**Figure 4:**
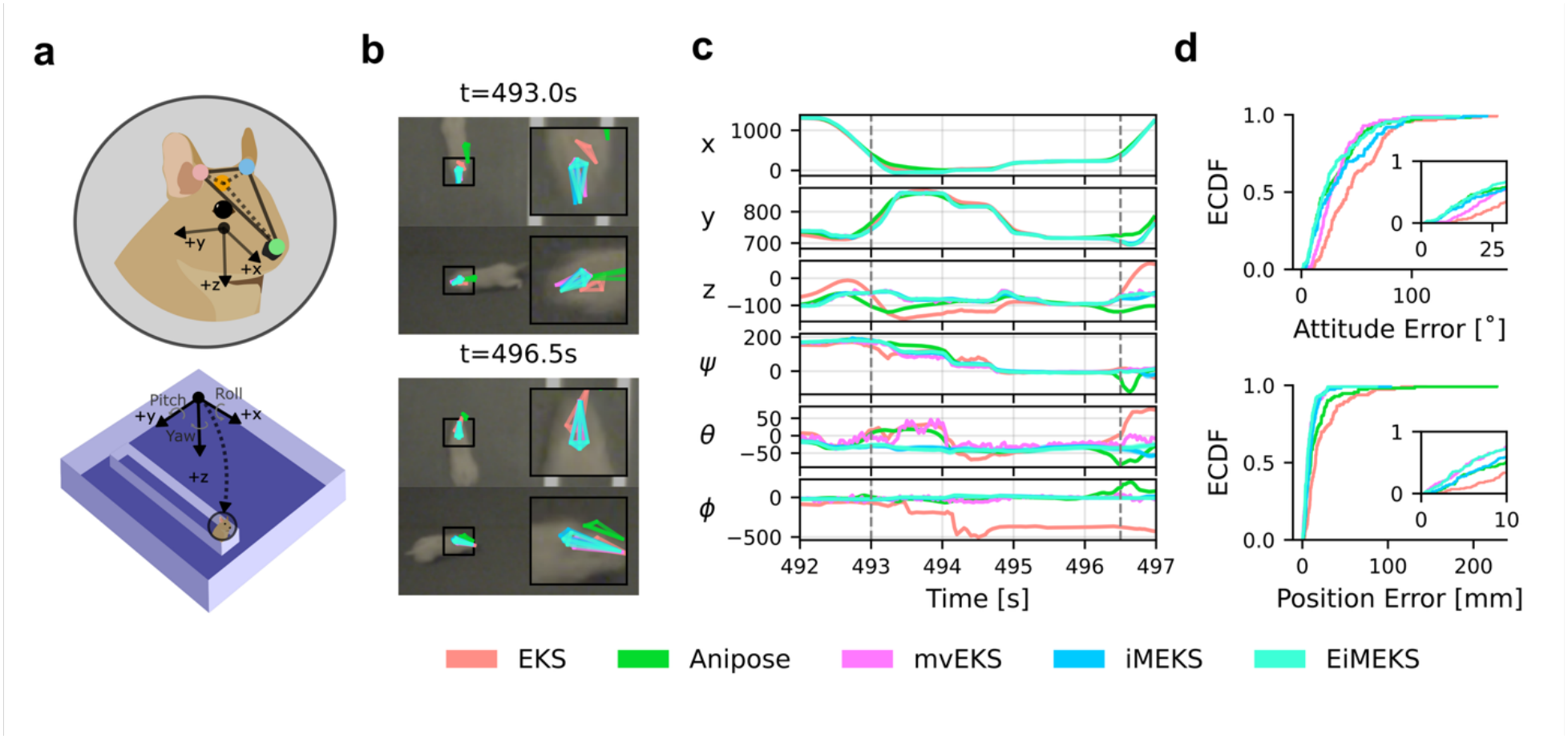
EiMEKS performance on markerless pose estimation. The same experimental setup depicted in Fig. 3d was used to acquire videos of an unmarked degu navigating an open field. Pose estimates derived for two such datasets are evaluated. **a**, Four keypoints (nose, ears and neck base) were tracked using DeepLabCut. A 3-D rigid body model of these features was inferred from data and the pose of this model head relative to the WRF illustrated in **a** is reported throughout (see Methods). **b**, Raw video frames at two time points in this dataset with results of both single-network and ensemble variants of EiMEKS as well as estimates derived from Anipose, EKS and mvEKS overlaid. Note that mvEKS and Anipose derived estimates can lag (top) or lead (bottom) the head during fast movements. **c**, Example traces of pose estimates for all algorithms. Dashed gray vertical lines indicate time-points depicted in **b. d**, Empirical CDFs of attitude (top) and position (bottom) errors on frames with significant disagreement. Friedman tests, with frames as blocks, assessed whether errors differed across methods (attitude: Q = 41.819, p < 0.0001; position: Q = 120.857, p < 0.0001). Pairwise differences were assessed with Nemenyi post hoc tests (Supplementary Table 4).

## Discussion

In this study, we introduced EiMEKS, a smoother that estimates the 6-DOF pose of the head directly from multi-view 2-D keypoint detections by treating them as noisy measurements of a rigid body. Rather than smoothing keypoints and aligning a head model afterward, EiMEKS incorporates the head geometry into its observation model. This design was most advantageous when the head was poorly observed, due to frequent occlusions or fewer cameras, and it remained competitive with anatomically defined keypoints that only approximately satisfy the rigid-body assumption. Its posterior also yields confidence scores that successfully identify frames with accurate pose estimates, and integrating accelerometer measurements further improved accuracy under occlusion.

### Why a rigid-body latent state helps

Rigidity helps in two ways. First, it couples the keypoints within each frame. Keypoints seen by one camera cannot be triangulated, and misdetections in one of two views can produce errors that propagate into the pose estimate. Because EiMEKS instead predicts where every keypoint should appear in every view, it can test each detection against that prediction, rejecting any whose squared Mahalanobis distance from the predicted measurement is improbably large, without discarding detections of the same keypoint in other views. Heuristic pre-screening, such as the confidence thresholds and median-filter deviations used by Anipose and in our own preprocessing, cannot tell whether a detection is geometrically consistent.

Second, rigidity constrains how keypoints move over time. Anipose penalizes each keypoint’s frame-to-frame displacement uniformly, which discourages the unequal displacements produced by rotation, since keypoints farther from the axis move more (Fig. 3b). In EiMEKS, the estimated linear and angular velocities instead predict where each keypoint, including an occluded one, should appear next. Both advantages matter most when views are scarce.

The comparison methods behaved consistently with this view. On Rat 7M, methods other than EKS produced comparable mean errors with six cameras, but with four or fewer cameras EiMEKS produced lower position and attitude errors than EKS, Anipose and mvEKS. On frames where methods disagreed, both EiMEKS and iMEKS were more accurate than every reference method at every camera count. Because iMEKS, like Anipose, uses a single network, this suggests that modeling rigid-body dynamics improves estimates even without ensemble inference, a result consistent with the LED dataset, where iMEKS was more accurate than Anipose in position on the annotated frames and on frames where the two disagreed. On the LED dataset, Anipose diverged from EiMEKS during occlusions and was less accurate on these frames, consistently underestimating head rotation: it appeared to hold the pose observed before the occlusion and then snap to the nearest consistent pose once the occluded keypoints reappeared. mvEKS was the strongest reference method, consistent with the importance of an accurate observation model and the benefits of ensemble inference; unlike EiMEKS, however, it does not constrain the keypoints to move together as a rigid body, causing it to occasionally produce geometrically inconsistent 3-D keypoint coordinates that result in pose errors.

### Confidence scores

Confidence scores derived from the posterior successfully identified frames with accurate pose estimates (ROC AUC 0.911 for EiMEKS and 0.908 for iMEKS). Because each score is the posterior probability that the position and attitude errors fall within stated tolerances, it can be interpreted in physical units. On frames that EiMEKS rated as confident, it remained more accurate than every other method where their estimates disagreed. The scores therefore offer a practical way to screen estimates before downstream analysis, which is not readily available using existing pipelines.

The fact that iMEKS-derived confidence scores identified accurate frames as well as EiMEKS, despite using fixed noise level for each keypoint, suggests that much of the posterior’s information derives from the number and identity of the detected keypoints and their agreement with the process model predictions, rather than from frame-specific detector uncertainty. Ensembles whose members agree on an incorrect detection remain a failure mode; inflating the noise of detections inconsistent with the current pose, analogous to the variance inflation of Aharon et al. 2026^21^, would be a natural extension.

### Inertial measurements

Accelerometer measurements improved accuracy on the LED dataset. With accelerometer integration, EiMEKS was the most accurate method on the annotated frames, and both EiMEKS and iMEKS were more accurate than every other method on frames where their estimates disagreed. The improvement was most apparent for the single-network variant, which, with accelerometer integration, matched or exceeded the accuracy of the full ensemble without it. Because an inertial sensor adds little cost compared with running several networks on every frame, this suggests a practical alternative to ensemble inference when an inertial sensor can be mounted on the head. Treated as a measurement of gravity, the accelerometer constrains only pitch and roll, and does so least reliably during rapid movement. Because the accelerometer signal is low-pass filtered before integration, successive measurements are correlated over several frames, whereas the observation model treats them as independent. This can make the posterior overconfident in pitch and roll. We mitigate this by scaling the accelerometer noise variance with the local signal variance and imposing a floor on it. Gyroscope measurements, which constrain rotation about all three axes and map directly onto the angular velocity in the EiMEKS state, are a natural next step, and many recording headstages already include them^32^.

### Markerless head pose estimation

Anatomical keypoints are harder to use than rigid markers: they are labeled less consistently, and the ears and neck are not rigidly coupled to the skull. EiMEKS outperformed the EKS on the degu dataset, but its comparisons with Anipose and mvEKS were split, and iMEKS outperformed only the EKS. A rigid model may be too strict in this regime. Future work might consider relaxing the rigid body constraint. One remedy might be to augment the state with an offset for each keypoint relative to the rigid model, modeled as a mean-reverting process with small noise, so that the ears, for example, can shift relative to the skull while the head pose remains well defined.

### Design choices

EiMEKS is agnostic to the keypoint detector, requiring only 2-D detections and an estimate of their noise in each view. We focused on 2-D detectors because they remain widely used and, unlike networks that estimate 3-D coordinates directly^1,19^, do not require training labels from well-observed setups. They can also localize keypoints visible in a single camera, which EiMEKS uses directly. Pipelines built on 3-D networks could also benefit from EiMEKS, since these networks largely operate on single frames. The observation model required for this use case would correspond to an intermediate step of the current one, before projection into each camera.

We based EiMEKS on the MEKF rather than on sampling-based Bayesian methods for computational efficiency. Invariant extended Kalman filters (InEKF)^33^ are increasingly popular in nonlinear state estimation and may prove useful for 3-D networks, but their guarantees rely on invariance properties that the measurement model for 2-D keypoints lacks. Unlike the unscented Kalman filter over rotation vectors used by Monsees et al. 2022^24^, the MEKF avoids the singularities of rotation vectors and correctly treats the composition of rotations.

Finally, because the forward pass of EiMEKS is a filter, omitting the RTS smoothing pass yields a causal estimator suitable for real-time and closed-loop applications, provided that non-causal preprocessing, such as the forward–backward low-pass filter applied to the accelerometer, is replaced with a causal equivalent, at the cost of the information that future frames provide. In that setting, inertial measurements sampled faster than the video could also help bridge the latency of keypoint detection.

### Limitations of the study

EiMEKS requires calibration information for all cameras and a rigid body model of the tracked keypoints. A rigid body model can be inferred from data, although, as noted for anatomical keypoints, departures from rigidity may bias estimates toward the nearest rigid configuration.

Without camera calibration, by contrast, the observation model cannot be specified. While restrictive, this dependence is intentional: calibration is what allows the state of EiMEKS to be defined in physical units in the world frame, so that its estimates and their uncertainty can be interpreted directly. It also means, however, that calibration errors propagate into the pose estimates, so calibration quality should be carefully evaluated before running EiMEKS. Beyond diagnostic tools available during calibration (e.g. reprojection errors of the calibration target), the reprojection error of static landmarks in the behavioral videos can reveal whether cameras moved after calibration. If they did, the extrinsics may be re-estimated from the recordings themselves by using the rigid body as a calibration target if its geometry is known exactly (similar to a calibration wand^34,35^), or even the experimental subject itself, as has been reported recently^36^.

Without motion capture, ground truth for the LED and degu datasets was obtained by manual annotation. Because methods agreed closely on most frames, we prioritized annotating frames where methods’ estimates disagreed and the EiMEKS variants being compared were confident. These frames therefore reflect difficult cases rather than typical accuracy, and the selection favors frames that EiMEKS estimates well, so the corresponding comparisons should be interpreted alongside the Rat 7M results, where mocap ground truth was available for every frame.

### Conclusion

While EiMEKS was motivated by the problem of head pose estimation, nothing described in this study is specific to the head. Any rigid body tracked with three or more non-coplanar keypoints could be estimated the same way, such as an implant, a manipulated object, or another body segment, and the framework could in principle be extended to articulated bodies composed of multiple rigid segments. Head pose is also an important variable in its own right, particularly in studies of freely behaving animals, a technically challenging direction that many labs are pursuing. Without head fixation, the experimenter no longer controls what an animal perceives, and head pose provides crucial information about the sensory cues available to it.

More broadly, our results further illustrate the value of the state space modeling framework in behavioral quantification from video. This approach allows the structure of the problem to constrain inference, resulting in better estimates, and enabling quantification of uncertainty about the quantities of scientific interest.

## Resource availability

### Lead contact

Requests for further information and resources should be directed to and will be fulfilled by the lead contact, Athanassios G. Siapas.

### Materials availability

This study did not generate new reagents.

### Data and code availability

Python implementations of all variants of EiMEKS benchmarked in this study are provided at https://github.com/Siapas-Laboratory/eimeks-code along with documentation.

## Acknowledgments

We thank Jonathan Kenny for maintaining the lab servers used for data storage and analysis. We thank Kevin Shan for developing our original position extraction pipeline that inspired the current work. We thank Brian Hu for developing the video acquisition software. This work was supported by NIH grants R01NS121918, R01NS135465, grant N000142112928, and a Caltech Chen Institute Fellowship.

## Author Contributions

Conceptualization, N.T.N., E.V.L., and A.G.S; methodology, N.T.N. and E.V.L.; validation, N.T.N.; investigation, N.T.N., E.V.L., and A.G.S; formal analysis, N.T.N.; visualization, N.T.N.; writing – original draft, N.T.N.; writing – review and editing, N.T.N., E.V.L., and A.G.S; funding acquisition, E.V.L. and A.G.S.; supervision, E.V.L. and A.G.S.

## Methods

### Experimental model and study participants details

#### RAT 7M

The Rat 7M dataset was collected in a previous study^1^ and information on the animals and procedures is available in the original publication.

#### ANIMALS

All procedures were approved by the Caltech Institutional Animal Care and Use Committee and conducted in accordance with NIH guidelines for the care and use of laboratory animals. The LED dataset was collected from one male Long-Evans rat (Charles River; 4 months old at the start of experiments; 524 g). The degu dataset was collected from one female *Octodon degu* (KyTy Critters; 22 months old; 235.5; 235.5 g). The rat was housed individually for the duration of the experiment; the degu was housed with a cagemate. Animals were kept on 12:12 h light–dark cycle, with experiments conducted during the light phase. Food was available ad libitum. During behavioral training and testing, both animals were water-restricted to maintain at least 85% of their free-drinking body weight and received water primarily as reward during the tasks, supplemented as needed to maintain body weight.

### Method Details

#### RAT 7M DATASET

Rat 7M is a publicly available dataset containing 7 recordings of 5 rats exploring a behavioral arena, each captured from 6 calibrated camera views at 30 Hz, for a total of approximately 10.6 hours of video. Each rat was equipped with 20 retroreflective markers whose 3-D positions were tracked simultaneously with a commercial motion capture system at 30 Hz. Three of these markers were rigidly mounted to the head via an L-bracket, and only these were used for head pose estimation. Camera calibration parameters provided with the dataset were used for all projection and triangulation.

#### LED AND DEGU DATASETS

##### Recording environments

Recordings were made in two environments: a T-maze (stem 51.5”, arms 43”, track width 3”, walls 2” high, elevated 27” above the ground), and an open field (72”× 70.25”, walls 18” high) with a linear track (60” long, 4.75” wide, walls 6” high) placed on its floor. Each environment was equipped with two FLIR Blackfly cameras (BFS-U3-32S4C; 2048 × 1536 px), one mounted above the environment for a top-down view and the other mounted at an oblique angle. Frame acquisition was triggered by a shared 30 Hz TTL, and each camera emitted a TTL pulse upon each frame acquisition. These pulses were timestamped using a National Instruments PXI-6284, and the timestamps were used to align the video streams post hoc.

##### Camera calibration

Cameras were calibrated before data collection using standard OpenCV methods and a chessboard target (10 × 11 squares, 40 mm each). Intrinsic parameters were estimated separately for each camera from a subset of images in which the target covered a large area of the image: chessboard corners were detected with cv.findChessboardCorners, refined to subpixel accuracy with cv.cornerSubPix, and passed to cv.calibrateCamera. For extrinsic parameters, the pose of a reference camera was first estimated with cv.solvePnP from a single image in which the target was placed to define the origin and axes of the world frame on the floor of the environment, with the z-axis pointing down. The pose of the second camera was then estimated with cv.stereoCalibrate from a set of synchronized image pairs, with intrinsic parameters held fixed.

##### Behavioral tasks

In the T-maze, the animal performed an LED-guided navigation task. White LEDs above the water ports at the ends of all three arms cued the animal toward the port where it would receive a water reward. On alternate trials, the animal was cued toward the stem of the maze; on the remaining trials, it was cued toward the left or right arm at random. In the open field, the animal collected water rewards by alternating between the two ends of the linear track. Reward delivery was lick-triggered: the animal had to lick 2 times on one port and 20 times on the other before water was delivered. The walls of the open field linear track were low enough that the animals frequently climbed over them and explored the entire environment. They also occasionally climbed on top of the reward modules at the ends of the track.

##### LED dataset

The LED dataset consists of 4 recordings (35–48 min each) from a single Long-Evans rat, 2 recordings in each environment. Prior to any behavioral training, the rat underwent surgery to secure a custom 3-D printed cranial implant. Surgery was performed in a stereotaxic frame under 1-4% isoflurane following aseptic technique. There were 2 threaded holes in the implant to facilitate mounting a custom bracket with three LEDs and an inertial measurement unit (IMU; SEN-10121). The bracket was secured to the implant at the end of the surgery while the animal was still anesthetized. IMU data were sampled at 100 Hz, and TTL pulses accompanying the IMU samples were timestamped by the same PXI-6284 used to timestamp video frames, enabling post-hoc alignment.

##### Degu dataset

The degu dataset consists of 2 recordings (~26 min each) from an unimplanted *Octodon degu* performing the linear track task in the open field environment described above.

### Quantification and statistical analysis

#### RAT 7M DATA PREPARATION

Following Dunn et al. 2021^1^, the first 30 minutes of each recording were used as a training pool for 2-D keypoint detection. For each recording, we sampled 10 frames from each of 40 clusters derived by running K-means on the mocap data, where each sample was a 60-dimensional vector (3 * 20 keypoints) of the concatenated 3-D marker coordinates. This resulted in 400 frames per recording and 2,800 frames in total. The 3-D coordinates of all markers in each selected frame were projected into all six camera views using the provided calibration parameters to generate training labels.

Many of these projected labels correspond to markers that are occluded in the given view. Training on such labels teaches networks to predict keypoint locations confidently even when they are not visible, which results in poorly calibrated confidence estimates. We therefore removed labels for the three head markers that were likely self-occluded, treating them as missing in the training data. To identify these, we modeled the head as a box extending 10 mm below the plane of the head markers. The top face of the box was the bounding rectangle of the three markers in the head-fixed x–y plane, with its length and width enlarged by 5% to provide a margin. A marker was considered occluded in a given view if the ray from the camera center to the marker intersected the box before reaching the marker. Labels for other markers were not filtered.

#### LED AND DEGU DATA PREPARATION

##### Training labels

Separate ensembles were trained to perform inference on the LED T-maze recordings, the LED open field recordings and degu recordings. For each of these ensembles, frames were selected for labeling from a separate collection of recordings of the same animals in the same environments. For each of these recordings, DeepLabCut’s k-means–based frame extraction was performed separately on the video from each camera. This resulted in 209 frames for the LED T-maze dataset, 179 frames for the LED open field dataset and 96 frames for the degu dataset across both cameras. All keypoints were labeled manually in the DeepLabCut labeling interface. For LED datasets, the three LEDs on the bracket were tracked along with 2 points on the spine, the tail base, 2 points along the tail and the tip of the tail. For the degu dataset, the nose, ears, neck, 2 points on the spine, tail base, tail midpoint and tail end were labeled. Keypoints that were not visible in a given view were left unlabeled, so that networks would learn to assign low confidence to occluded keypoints, consistent with the treatment of occluded markers in Rat 7M.

##### Inertial data

Accelerometer measurements were calibrated using a recording in which the sensor was slowly rotated through all orientations while minimizing linear acceleration, so that each axis was aligned both with and against gravity. For each axis, the minimum and maximum readings during this sweep were taken to correspond to −1 g and +1 g; raw measurements were offset by the midpoint of this range and divided by half its span, yielding accelerations in units of g. Calibrated measurements were then rotated into the head frame using the sensor’s known orientation relative to the head. IMU samples were timestamped on the shared PXI-6284 clock. After low-pass filtering (see *Integration of Accelerometer Measurements*), each video frame was paired with the IMU sample nearest in time.

#### 2-D KEYPOINT TRACKING

All 2-D detection ensembles consisted of five ResNet-50–based networks that were trained using DeepLabCut v3.0.1 with default training settings. Each network was trained for 200 epochs on a different random split of the labeled frames (95% training, 5% held out), generated with DeepLabCut’s shuffle feature, and the snapshot with the lowest error on the held-out split was used for inference. Inference was performed on all videos using a custom batched implementation of dynamic cropping. For each batch of 8 frames, a bounding box of 512 px was centered on the confidence-weighted centroid of the keypoints detected in the last frame of the preceding batch. All frames in the batch were cropped to this box and processed by the network together. For the first batch, and whenever at least 75% of the tracked keypoints in a frame had confidence below 0.5, the full frame was used instead.

#### EIMEKS DETAILS

In the following sections we provide the mathematical details of EiMEKS.

##### Smoother Formulation

EiMEKS estimates the state vector *x* = [*p*^T^ *v*^T^ *δθ*^T^ *δω*^T^]^T^ together with nominal states *q*_*n*_ ∈ ℍ_1_ and *ω*_*n*_ ∈ ℝ^3^, where *p* and *v* are the position and linear velocity of the rigid body. The error states *δθ* ∈ ℝ^3^ and *δω* ∈ ℝ^3^ combine with the nominal states to give the attitude *q* ∈ ℍ_1_ and angular velocity *ω* ∈ ℝ^3^,

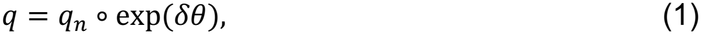

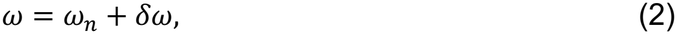

where ∘ denotes quaternion multiplication and exp(⋅) maps a rotation vector to the corresponding unit quaternion, with inverse log(⋅)^2^. Explicit expressions for exp(⋅) and log(⋅), their Jacobians, and the quaternion algebra used in our implementation are given in Methods S1.

After each measurement update, the error states are reset to zero by absorbing them into the nominal states through (1) and (2). This changes how the estimate is represented, not the estimate itself. Position and velocity are unaffected, and the covariance is transported through the reset as *P* ← *G P G*^T^, where *G* is the Jacobian of the reset with respect to the state vector. *G* is the identity except for its attitude block, which is derived in Methods S1.

##### Process Model

The attitude kinematics and error-state dynamics follow the MEKF^2^. Because no gyroscope is used, the angular velocity is itself a state, as in attitude estimation without rate gyroscopes^3^ and optical rigid-body tracking^4^. We model both the linear and angular velocity with damped dynamics to prevent the estimate from diverging when measurements are absent and to capture the tendency of animals to move in bursts. The position can optionally be pulled toward a set height *z*′. The true states evolve as

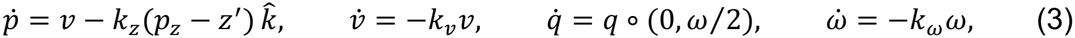

Where 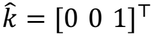, and the nominal states as 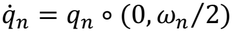 and 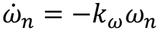. The error states then obey

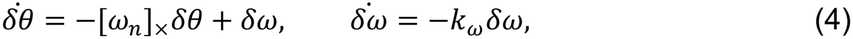

where [*a*]_×_ is the skew-symmetric matrix satisfying [*a*]_×_*b* = *a* × *b*. The first relation is derived in^2^; the sign of *δω* differs from theirs because we define *ω* = *ω*_*n*_ + *δω* rather than subtracting a gyroscope bias. The second follows from (2). We set *k*_*z*_ = 0, *k*_*v*_ = 5 and *k*_*ω*_ = 24 in all analyses.

Discretizing with step Δ*t* gives an update that is affine in *x, f*(*x, q*_*n*_, *ω*_*n*_, Δ*t*) = *F*_*i*_ *x* + *b*, where *b* is zero except for its position entries, 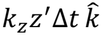 (*b* = 0 here), and

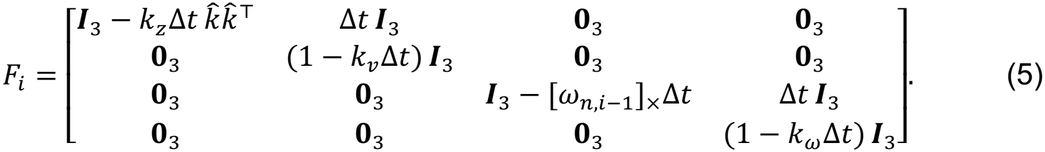

No further linearization is therefore needed in the prediction step: for a posterior 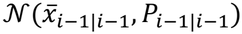 and process noise *w*_*i*_ ~ *N*(**0**, *Q*_*i*_), the prior is 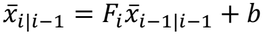 with 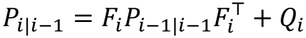. The nominal states are propagated as

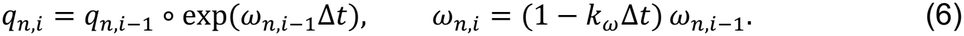

Because the reset sets the error states to zero after each update and *F*_*i*_ maps zero error states to zero, the predicted error states also have zero mean: the predicted attitude and angular velocity are carried by the nominal states, and the error states carry only their uncertainty through *P*_*i*|*i*−1_.

##### Observation Model

Let *m*_*j*_ ∈ ℝ^3^ be the coordinates of the *j*-th tracked keypoint in the rigid body’s reference frame, and 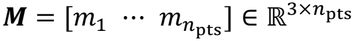 the matrix of all *n*_pts_ points. The observation model maps these coordinates to the world frame and then to pixel coordinates in each camera under a pinhole model with radial–tangential distortion. Alternative distortion models (e.g., fisheye) are not considered here, although the approach generalizes. We derive its Jacobian analytically, step by step.

For a given state vector *x* and nominal attitude *q*_*n*_, the *j*-th keypoint in the world frame is

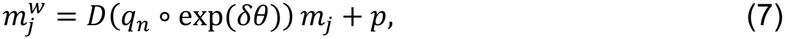

where *D:* ℍ_1_ → SO(3) maps a unit quaternion *q* = (*q*_*w*_, *q*_*x*_, *q*_y_, *q*_*z*_) to its rotation matrix^2^,

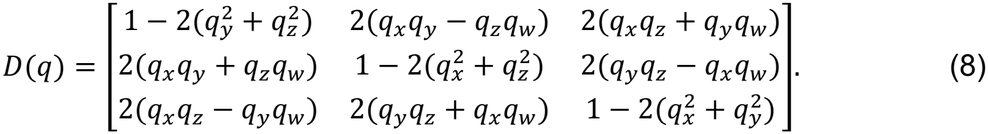

Its Jacobian with respect to the state is

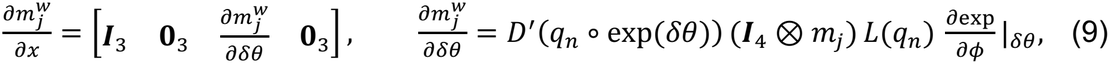

where ⊗ is the Kronecker product, *D*′(*q*) ∈ ℝ^3×12^ concatenates the derivatives of *D* with respect to the four components of *q*, and *L*(*q*_*n*_) ∂exp/∂*ϕ* is the derivative of *q*_*n*_ ∘ exp(*δθ*) with respect to *δθ*; explicit expressions for *D*′, *L* and ∂exp/∂*ϕ* are given in Methods S1.

The pixel coordinates of keypoint *j* in camera *c* follow the pinhole model with radial–tangential distortion^5^:

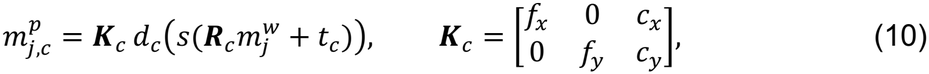

where ***R***_*c*_ and *t*_*c*_ are the world-to-camera extrinsics and ***K***_*c*_ holds the focal lengths (in pixels) and principal point of camera *c*. The map *s* takes a camera-frame point *X*_*c*_ = [*X Y Z*]^T^, *Z* > 0, to normalized image coordinates and their squared radius,

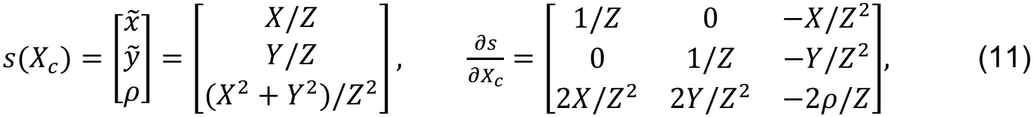

and *d*_*c*_ applies camera *c*’s distortion coefficients (*k*_1_, *k*_2_, *p*_1_, *p*_2_, *k*_3_):

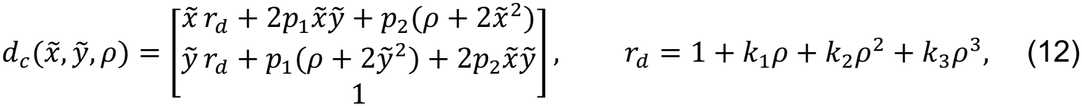

with Jacobian

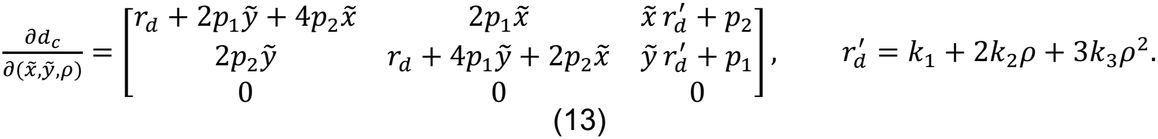

By the chain rule, the Jacobian of one 2-D measurement is

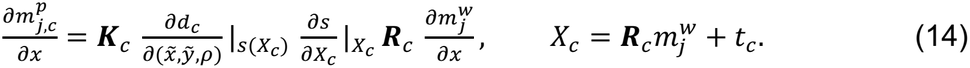

At each time step, each camera *c* = 1, …, *n*_*cams*_ produces 2-D detections 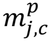 of the keypoints *j* = 1, …, *n*_pts_, which we stack in a fixed order into the observation vector

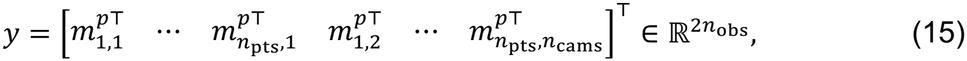

where *n*_obs_ = *n*_*cams*_*n*_pts_ is the number of 2-D sub-observations. The observation model *h*(*x, q*_*n*_, *ω*_*n*_) applies the world-to-pixel transformation to each keypoint–camera pair, and its Jacobian *H* = *∂h*/*∂x* stacks the individual Jacobians in the same order.

##### Rigid Body Model Specification

To fully specify the observation model, we must specify a 3-D model ***M*** of the tracked keypoints on the head, expressed in a head-fixed coordinate frame. In all datasets, the head-fixed frame is right-handed with the x-axis pointing forward. For the LED and degu datasets it follows a forward-right-down convention (the y-axis points to the animal’s right and the z-axis points down), and the world z-axis points down, along gravity. For Rat 7M, whose world z-axis points up, the head-fixed frame instead follows a forward-left-up convention (the y-axis points to the animal’s left and the z-axis points up). How ***M*** was obtained depended on how much was known in advance about the geometry of the tracked keypoints.

###### Rat 7M

The three head-mounted mocap markers (HeadF, HeadB, and HeadL) are rigidly attached to the head via an L-bracket, but their exact relative positions are not provided with the dataset. We therefore estimated the marker geometry from the mocap data separately for each recording. The pairwise distances between the three markers were computed in every frame, and the median of each distance across frames was taken as its true value. The markers were then placed in a plane consistent with these distances: HeadB at the origin, HeadF along the positive x-axis, and HeadL at the position determined by its distances to the other two markers, on the positive y side (the animal’s left). The configuration was then translated within the plane so that the centroid of the markers lay on the z-axis, and all three markers were placed at z = 40 mm. The origin of the head frame therefore lies 40 mm below the marker centroid, along the normal to the plane of the markers.

###### LED dataset

The LEDs were rigidly mounted on a bracket of known geometry, so ***M*** was defined directly from the bracket’s design specifications. The LEDs were arranged in an L-shape with the following coordinates (in mm) in the head frame: blue, (19.7, −12.7, -h); red, (−19.7, −12.7, -h); and green, (−19.7, 12.7, -h), where h = 20 mm is the approximate height of the bracket above the center of the rat’s head. The accelerometer was located at (0, −20, −15) mm in the head frame, with its axes aligned with those of the head frame after permuting and sign-flipping the raw sensor axes to match the forward-right-down convention. Because the accelerometer observation model assumes that the sensor lies at the origin of the frame being estimated, the model coordinates were translated so that the accelerometer was at the origin before running the accelerometer-integrated smoothers, and the resulting pose trajectories were transformed back into the head frame after inference.

###### Degu dataset

For anatomically defined keypoints, the relative geometry is not known in advance and must be approximated from data. We first collected all frames in which every relevant keypoint was detected with likelihood greater than 0.5 in at least two cameras. For each of these frames, we triangulated the keypoints using the Direct Linear Transform (DLT) and subtracted the centroid of the resulting point cloud. We then computed the pairwise distance matrix Δ_*f*_ of the keypoints in each frame *f*, as well as the element-wise median distance matrix 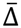 across all frames. The frame whose geometry was most typical, i.e., the one minimizing 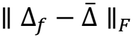, was selected as the reference frame. Next, we used the Kabsch algorithm to estimate the attitude of every centered point cloud relative to the reference, and rotated the reference point cloud by the rotation corresponding to the median yaw, pitch, and roll across these attitudes. The resulting model has its origin at the centroid of the keypoints and is oriented according to the animal’s typical head posture. Pitch and roll are well constrained by this procedure, because the head is typically held near level. Yaw, however, is not, because freely moving animals face all directions, so the heading of ***M*** relative to the animal’s forward axis remains arbitrary. The orientation of ***M*** was therefore adjusted by manual inspection of rotated versions of ***M***. This procedure can be applied to any dataset in which the head geometry is not known in advance.

##### Integration of Accelerometer Measurements

Unlike the standard MEKF, we use only the accelerometer from the IMU. An accelerometer measures specific force, the acceleration of the sensor relative to free fall. Acceleration due to movement appears mainly at high frequencies, whereas the low-frequency component reflects gravity plus a slowly drifting bias. Following Meyer et al. 2018^6^, we isolate this component by low-pass filtering the raw signal with a second-order Butterworth filter (2 Hz cutoff) applied forward and backward. The filtered signal is matched to the video frame times and appended to the observation vector as one additional sub-observation, so that *n*_obs_ = *n*_*cams*_*n*_pts_ + 1 and 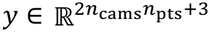.

To account for the bias, we append a non-error state *b*_*a*_ ∈ ℝ^3^ to *x* and model it as a random walk, leaving the rest of the process model unchanged, so that the transition matrix becomes d*i*ag(*F*_*i*_, ***I***_3_). With accelerations in units of standard gravity and 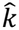 the world *z*-axis, which points down along gravity, a stationary sensor measures 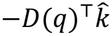. Assuming the sensor lies at the origin of the body frame (see Rigid Body Model Specification), the accelerometer observation model is

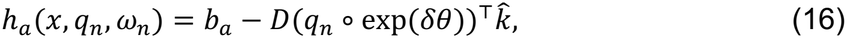

with Jacobian

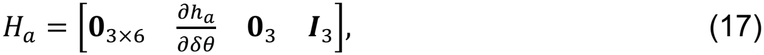

Where

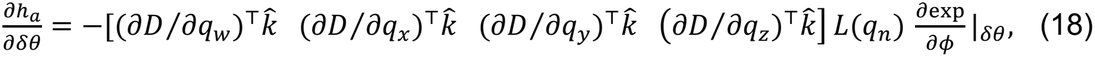

with the derivatives of *D* evaluated at *q*_*n*_ ∘ exp(*δθ*).

##### Outlier Rejection

Before running EiMEKS, pixel coordinate measurements are pre-screened for outliers according to two metrics: 1) the mean confidence scores across the ensemble and 2) pixel deviations from median filtered keypoint trajectories. Measurements with mean confidence scores less than a threshold or pixel deviations greater than a threshold are removed. In this study, we set a confidence score threshold of 0 (i.e. no measurements are removed based on DeepLabCut confidence scores alone) and a pixel deviation threshold of 25. The median filtered keypoint trajectories are computed with a window size of 5 (i.e. 167 ms at 30 FPS).

The remaining measurements are further screened during estimation following an outlier-rejection procedure based on the squared Mahalanobis distance. Specifically, for each time step, the prior distribution over the state vector induces a prior distribution over each sub-measurement via the observation model. Thus, for each sub-measurement we compute its squared Mahalanobis distance 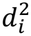 relative to its prior. Under the null hypothesis that a sub-measurement is consistent with the prior, the test statistic 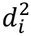 follows a *χ*^2^(2) distribution for pixel coordinates and *χ*^2^(3) for accelerometer readings. We therefore reject sub-measurements using a Bonferroni-corrected threshold

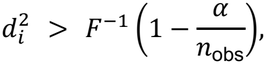

at significance level *α*, where *F*^−1^ denotes the quantile function of the appropriate null distribution. If no sub-measurements remain after outlier rejection, we skip the update step. Otherwise, the update uses only the retained sub-measurements. To keep array shapes fixed for just-in-time compilation in JAX, we implement this by masking rather than removing rejected sub-measurements: their innovation residuals and rows of the observation Jacobian *H* are set to zero, and their rows and columns of the innovation covariance are replaced with those of the identity matrix. This gives rejected sub-measurements zero Kalman gain, so the resulting state and covariance updates are identical to updating with the retained sub-measurements alone. For all analyses in this study we set *α* = 0.001.

##### Measurement Update and Smoothing

Because the observation model is strongly nonlinear in attitude, a single linearization about the predicted state can be inaccurate when the prior is far from the measurements, for example after an occlusion. We therefore use the iterated EKF update, which applies Gauss–Newton iterations to find the maximum a posteriori estimate of the state at each frame given its prior and measurements^7^, in the error-state form of He et al. 2021^8^. That form re-expresses the prior on the attitude error about the current estimate at each iteration; the remaining states are additive, so their prior carries over unchanged, with the angular velocity offset by the change in its nominal value. Iterations stop when the step between iterates falls below *ϵ* = 10^−6^ or after *n*_*i*ter_ = 201 iterations. After the forward pass, a backward multiplicative Rauch–Tung–Striebel pass^9^, as formulated by^10^, refines each estimate using all later measurements; as is common, the change of tangent space between frames is neglected in the covariance update. Both steps are given in full in Methods S1 and summarized in Algorithm S1.

##### Specifying Process and Measurement Noise

Fitting state space models is often complicated by the need to fine-tune the process and measurement noise. Specifically, the covariances of these noise terms must be set appropriately to balance the weight assigned to new measurements when compared against model-derived priors. In EiMEKS, we have standardized the construction of these covariances and introduced intuitive parameters for fine-tuning.

The process noise covariance *Q*_*i*_ is set dynamically as a function of the time step Δ*t*. We assume independent noise for all components of our state vector *x* such that *Q*_*i*_ is diagonal. Parameters set by the user specify the standard deviation of the process noise of each state per unit time. Specifically, *σ* sets the standard deviation of the process noise per unit time for *p* and *δθ*. For all other states, the standard deviation of the process noise is set equal to the state’s maximum expected time rate of change. For example, for linear velocity, we set the standard deviation of the process noise equal to the maximum expected linear acceleration 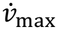. Similarly, for *δω* we set the process noise equal to the maximum expected angular acceleration 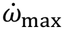, and for *b*_*a*_ we use the maximum expected bias drift velocity 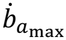, such that for a given time step,

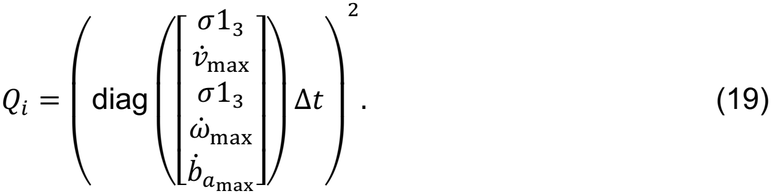

For all analyses in this study we set *σ* = 0.01, 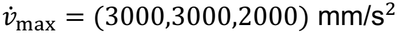, 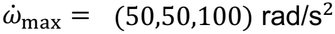, and 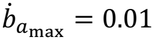, using the same values for all datasets.

Measurement noise is similarly assumed to have diagonal covariance. For 2-D detections, users must specify a minimum variance *R*_m*in*_ for the measurement noise. We recommend basing it on the pixel-wise mean squared error (MSE) of the networks for each keypoint on a held-out test set, for example the smallest MSE across keypoints; in DeepLabCut, these errors may be obtained using the *evaluate_network* command. Similarly to Biderman et al. 2024^11^, for each keypoint in each frame we take the median of the estimates across the ensemble as the measurement and compute their variance across networks independently for x and y. The measurement noise is then set for each measurement as the sum of this ensemble variance and *R*_m*in*_. In this study we set *R*_m*in*_ = 25 px^2^ for Rat 7M, 1 px^2^ for the LED T-maze and open field recordings, and 6.25 px^2^ for the degu dataset. In the non-ensemble case users instead set a constant variance 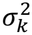 for each of the tracked keypoints, which we recommend setting equal to that keypoint’s MSE. For our datasets, this corresponded to *σ*_*k*_ values of: Rat 7M, 7.93, 7.22 and 5.37 px (HeadF, HeadB and HeadL); LED T-maze, 1.5, 1.8 and 3.3 px (blue, red and green LEDs); LED open field, 3.28, 1.36 and 1.59 px (blue, red and green LEDs); and degu, 2.5, 3.4, 3.4 and 4 px (nose, neck, left ear and right ear). Optionally, the per-frame variance of each detection can be divided by the corresponding confidence score: in the non-ensemble case 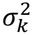 is divided by the network’s confidence score, and in the ensemble case the ensemble variance is divided by the mean score across networks before *R*_min_ is added. In this study, this scaling was used in all analyses.

Measurement noise for the filtered accelerometer observations is estimated adaptively by computing a rolling variance of the filtered signal. At each time point, the noise variance for each axis is set to the sum of a user-specified minimum variance and the rolling variance scaled by a user-defined constant. In this study, we used a 2s long rolling window, a minimum accelerometer noise variance of 0.01 and a scaling coefficient of 0.1.

##### Uncertainty Quantification

One important advantage of the probabilistic state-space framework is that EiMEKS yields a local approximation to the posterior distribution over the latent state at each time step. The posterior covariance therefore provides a principled, time-resolved measure of estimation uncertainty. We quantified uncertainty in position and attitude separately, using the 3 × 3 marginal posterior covariances of the position (Σ_*p*_) and the attitude error state (Σ_*δθ*_), respectively. To summarize the overall size of each posterior, we computed its differential entropy,

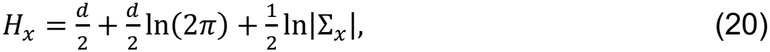

for *d* = 3 and *x* ∈ {*p, δθ*} (Fig. S2).

For screening individual pose estimates, we constructed a confidence score from the posterior probabilities that the position and attitude errors lie within specified tolerances. In particular, we define separate confidence scores

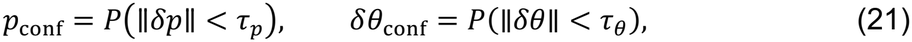

where 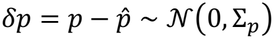 and *δθ* ~ *N*(0, Σ_*δθ*_). Because *δp* and *δθ* are both zero-mean Gaussians, their squared magnitudes can be written as

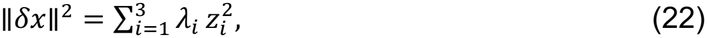

where *λ*_*i*_ are the eigenvalues of Σ_*x*_ and *z*_*i*_ are independent standard normal variables. Thus, each confidence score is equivalently the cumulative distribution function of a generalized chi-squared distribution evaluated at *τ*^2^. In practice, we estimated these probabilities by quasi-Monte Carlo integration: *N* = 2^12^ = 4096 standard normal samples were generated from a scrambled Sobol sequence with a fixed seed (SciPy), and the probability was taken as the fraction of samples for which 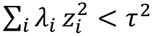. The same samples were used for every frame. Frames whose covariance contained non-finite values, or whose eigenvalues could not be computed, were assigned no score. The confidence score of the full pose was

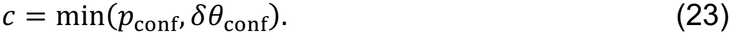

The attitude tolerance was *τ*_*θ*_ = 30° for all datasets. Position tolerances were set to half the distance between a reference pair of keypoints, rounded to the nearest millimeter: the closest pair of head markers for Rat 7M (*τ*_*p*_ = 10 mm), the closest pair of LEDs for the LED dataset (*τ*_*p*_ = 13 mm), and the nose and neck for the degu dataset (*τ*_*p*_ = 24 mm). For Rat 7M, these tolerances also served as the accuracy criteria for evaluating the confidence scores. Pose estimates with confidence scores above 0.95 were considered high-confidence.

When the posterior is tight relative to the tolerance, every sample may fall within it, so many frames receive a score of exactly 1. To rank such frames in ROC and precision–recall analyses, we broke these ties using the largest eigenvalue of the covariance relative to the tolerance,

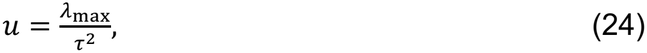

which governs the probability of exceeding the tolerance when the posterior is narrow. Each saturated score was replaced by

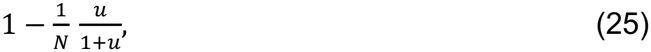

where *N* is the number of quasi-Monte Carlo samples. Because *u*/(1 + *u*) < 1, the replacement lies between 1 − 1/*N*, the largest score attainable without saturation, and 1, so it orders saturated frames by *u* without changing their order relative to any unsaturated frame. Ties were broken separately for the position and attitude scores, using the corresponding covariance and tolerance, before taking their minimum.

##### Re-formatting Attitude Estimates

For interpretability, attitude is expressed in Euler angles throughout the paper (intrinsic z-y-x convention). This is accomplished by composing posterior attitude errors with the corresponding nominal quaternions to obtain full posterior attitude estimates, which are then expressed in Euler angles. In order to express the posterior covariance in terms of this Euler angle representation, we linearize the mapping from rotation vectors to Euler angles about the posterior mean. This linearization allows the marginal covariance of the attitude error state to be propagated to an approximate posterior covariance over Euler angles via first-order error propagation, yielding a Gaussian approximation to the uncertainty in roll, pitch, and yaw. For plotting purposes, we used the diagonal entries of these covariance matrices to derive credible intervals.

###### COMPARISON PIPELINES

For comparison with existing approaches, we estimated head pose using pipelines based on Anipose^12^, the Ensemble Kalman Smoother (EKS)^11^, and the multi-view Ensemble Kalman Smoother (mvEKS)^13^. None of these tools returns head pose directly, so each pipeline consists of estimating 3-D keypoint trajectories followed by rigid alignment to the head model.

##### EKS and mvEKS

We used EKS and mvEKS v4.4.1. For EKS, we used the multi-camera linear variant, whose 3-D latent state is defined by a PCA-based linear approximation of perspective projection rather than by coordinates in the world frame; it returns smoothed 2-D trajectories for each camera. The latent state of mvEKS, in contrast, is the 3-D position of each keypoint in the world frame. In both smoothers, a smoothing parameter for each keypoint scales the process noise. On Rat 7M, both were run with default settings, under which these parameters are selected automatically, using the first minute of each recording. On the LED and degu datasets, automatically selected parameters produced qualitatively worse results for EKS, so its smoothing parameter was instead set to 1 for all keypoints; mvEKS used automatically selected parameters on all datasets. For EKS, the 3-D trajectories used for pose estimation were obtained by triangulating the smoothed 2-D trajectories with the Direct Linear Transform (DLT). The version of mvEKS used here returns the projections of its smoothed 3-D latent state into each camera view rather than the 3-D positions themselves, so we recovered its 3-D trajectories by DLT as well.

##### Anipose

2-D keypoint detections were first filtered using the standard Anipose pipeline (aniposelib v0.7.2). Outliers were rejected with a median filter (window of 5 frames, offset threshold of 25 px), followed by Viterbi smoothing (backward-looking window of 3 frames), with a detection confidence threshold of 0.5. Gaps were filled by spline interpolation with default settings.

Filtered keypoints with confidence scores below 0.5 were excluded, and the remaining keypoints were triangulated using Anipose’s optimization-based multi-view triangulation. For Rat 7M and the LED dataset, strong pairwise distance constraints were imposed between all pairs of head markers to enforce rigid geometry. For the degu dataset, weak pairwise constraints were applied between all tracked keypoints (nose, neck, and ears) to regularize triangulation while allowing nonrigid motion. In both cases, constraint lengths were estimated by Anipose from the data. The smoothness weight (*scale_smooth*) was set to 2 instead of the default value of 4, to mitigate observed over-smoothing. All other triangulation and optimization parameters were left at their default values.

##### Pose estimation

For all three pipelines, head pose was estimated independently in each frame by aligning the head model ***M*** (see *Rigid Body Model Specification*) to the 3-D keypoints using the Kabsch algorithm. Frames in which any keypoint was missing were excluded from downstream analyses.

###### GROUND TRUTH LABELS FOR RAT 7M

Ground-truth head poses for Rat 7M were derived from the motion capture data. In each frame of the evaluation period (all frames after the first 30 minutes of each recording), the head model ***M*** (see *Rigid Body Model Specification*) was aligned to the 3-D positions of the three head markers using the Kabsch algorithm. Mocap data were synchronized to the video frames as provided with the dataset.

To reduce the influence of motion capture errors, we applied two exclusion criteria that depend only on the mocap data itself. First, frames were excluded if any of the 3 head markers were missing (all three coordinates reported as zero, or undefined). Second, frames were excluded if the head markers violated the rigid-body assumption. Because the three head markers are mounted rigidly to a common bracket, the three pairwise distances between them should be constant up to measurement noise. For each recording, we took the median of each pairwise distance across frames as its reference length and computed a robust z-score for each frame, using the median absolute deviation from that reference scaled by 1.4826 as the noise estimate. A frame was excluded if any of the three distances deviated significantly from its reference, using a two-sided test at *α* = 0.0001, Bonferroni-corrected for the three pairs (|*z*| > 4.15). In the example recording, 5,481 of 72,000 evaluation frames (7.6%) were excluded, 1.5% for missing head markers and 6.1% for rigid-body violations, leaving 66,519 frames. Across all seven test sessions, 37,412 of 783,592 evaluation frames (4.8%) were excluded, 0.8% for missing head markers and 4.0% for rigid-body violations, leaving 746,180 frames.

###### GROUND TRUTH LABELS FOR LED AND DEGU DATASETS

Because the methods agreed closely on most frames, we focused manual annotation on frames where their estimates diverged. For each dataset, we identified frames in which the estimates of at least one pair of methods differed by more than 30 mm in position or 45° in attitude. Only frames for which every method produced an estimate and every EiMEKS variant assigned a confidence score above 0.95 were considered. Candidate frames separated by more than 5 s were sampled at random for annotation, and the annotated frames that met these criteria, again separated by more than 5 s within each recording, formed the evaluation set. This yielded 348 frames for the LED dataset and 113 frames for the degu dataset. For pairwise comparisons between methods, additional frames were annotated from those where at least one pair of methods other than EKS disagreed. Each pair was then evaluated on the annotated frames at which that pair disagreed, requiring confidence above the threshold only from the EiMEKS variants in the pair and again retaining only frames separated by more than 5 s. Because frames were selected for disagreement among methods, errors on these frames reflect performance in difficult cases rather than typical accuracy.

All annotations were performed by a single annotator who was blind to the estimates produced by each method. Annotation used one of two approaches. In the first, the pixel coordinates of all visible keypoints were labeled directly in each camera view using the DeepLabCut labeling interface. In the second, we used a custom graphical interface in which the annotator adjusted the 3-D position (x, y, z) and attitude (yaw, pitch, roll) of the rigid head model ***M*** with sliders, while the projections of the model keypoints were overlaid on the images from both cameras for visual feedback. The interface was initialized with a pose obtained by first triangulating raw network detections, not from the output of any method. Once the projected keypoints matched the visible features in all views, their pixel coordinates were saved in DeepLabCut’s label format. Because both approaches produced labels in the same format, annotations could be reviewed and refined with either tool.

In both cases, pose was estimated from the 2-D labels by minimizing the sum of squared reprojection errors across all labeled keypoints and views, using the trust-region reflective algorithm implemented in scipy.optimize.least_squares with attitude parameterized as a rotation vector. When all keypoints were labeled, the optimizer was initialized with a pose obtained by triangulating the keypoints with DLT and aligning ***M*** using the Kabsch algorithm. In frames with missing keypoints, the initial position was instead taken as the centroid of the keypoints that could be triangulated. Because missing keypoints frequently coincided with frames in which the head was pitched downward, the initial attitude in these frames was set to a nose-down pitch of 45° to improve convergence.

##### Pose error metrics

Pose estimates were compared with ground truth separately for position and attitude. Position error, *e*_*p*_, was defined as the Euclidean distance between the estimated and ground-truth positions of the origin of the head frame, in millimeters. Attitude (orientation) error, *e*_*θ*_, was defined as the angle of the rotation relating the estimated and ground-truth attitudes, i.e., the geodesic distance on SO(3). Given the estimated and ground-truth attitudes represented as rotation matrices 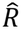 and *R*, respectively, this is the magnitude of the rotation vector corresponding to 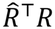, or equivalently

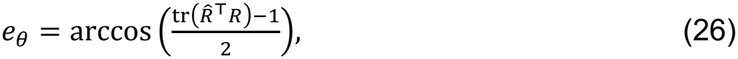

expressed in degrees. The same measures were used to quantify disagreement between pairs of methods, with one method’s estimate taking the place of the ground truth.

For Rat 7M, errors were summarized for each method and recording (or camera subset) as the mean error across frames,

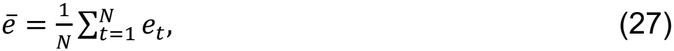

where *e*_*t*_ is the position or attitude error in frame *t* and *N* is the number of evaluated frames. For the LED and degu datasets, frame-wise errors on the annotated frames were analyzed directly.

##### Statistical analysis

Position and attitude errors were analyzed separately throughout, using a significance level of *α* = 0.05. Differences between multiple methods were assessed with Friedman tests followed by Nemenyi post hoc tests across all pairs of methods. In these analyses, *n* corresponds to recordings for Rat 7M (*n* = 7), and to annotated frames for the LED and degu datasets, which were separated by more than 5 s to reduce temporal dependence. Comparisons between EiMEKS and each other method across camera subsets used two-sided Wilcoxon signed-rank tests on log mean errors, paired by camera subset, with Holm correction within each combination of error metric and frame set. Pairwise comparisons on frames where two methods disagreed used two-sided Wilcoxon signed-rank tests on paired frame-wise errors, with Bonferroni correction across method pairs (and, for the camera-count analysis, across camera counts). Here, *n* corresponds to the frames of disagreement for each pair, pooled across recordings for the six-camera Rat 7M analysis and across camera subsets for the camera-count analysis. The ability of confidence scores to identify accurate frames was assessed with receiver operating characteristic (ROC) and precision–recall curves, with accurate frames (*e*_*p*_ < *τ*_*p*_ and *e*_*θ*_ < *τ*_*θ*_; see *Uncertainty Quantification*) as the positive class. In all box plots, boxes indicate the median and interquartile range, and whiskers extend to the most extreme values within 1.5 times the interquartile range of the box; outliers are not shown. Analyses were performed in Python using SciPy v1.15.3, scikit-posthocs v0.17.0, statsmodels v0.15.0, and scikit-learn v1.7.2. Test statistics, sample sizes, and p-values for each analysis are reported in the Results, figure legends, and Supplementary Tables 1–4.

## References

1. Dunn, T.W., Marshall, J.D., Severson, K.S., Aldarondo, D.E., Hildebrand, D.G.C., Chettih, S.N., Wang, W.L., Gellis, A.J., Carlson, D.E., Aronov, D., et al. (2021). Geometric deep learning enables 3D kinematic profiling across species and environments. Nat. Methods 2021 185 18, 564–573. 10.1038/s41592-021-01106-6.

2. Mathis, A., Mamidanna, P., Cury, K.M., Abe, T., Murthy, V.N., Mathis, M.W., and Bethge, M. (2018). DeepLabCut: markerless pose estimation of user-defined body parts with deep learning. Nat. Neurosci. 2018 219 21, 1281–1289. 10.1038/s41593-018-0209-y.

3. Pereira, T.D., Tabris, N., Matsliah, A., Turner, D.M., Li, J., Ravindranath, S., Papadoyannis, E.S., Normand, E., Deutsch, D.S., Wang, Z.Y., et al. (2022). SLEAP: A deep learning system for multi-animal pose tracking. Nat. Methods 2022 194 19, 486–495. 10.1038/s41592-022-01426-1.

4. O’Keefe, J., and Dostrovsky, J. (1971). The hippocampus as a spatial map. Preliminary evidence from unit activity in the freely-moving rat. Brain Res. 34, 171–175. 10.1016/0006-8993(71)90358-1.

5. Taube, J.S., Muller, R.U., and Ranck, J.B. (1990). Head-direction cells recorded from the postsubiculum in freely moving rats. I. Description and quantitative analysis. J. Neurosci. 10, 420–435. 10.1523/JNEUROSCI.10-02-00420.1990.

6. Bassett, J.P., and Taube, J.S. (2001). Neural Correlates for Angular Head Velocity in the Rat Dorsal Tegmental Nucleus. J. Neurosci. 21, 5740. 10.1523/JNEUROSCI.21-15-05740.2001.

7. Finkelstein, A., Derdikman, D., Rubin, A., Foerster, J.N., Las, L., and Ulanovsky, N. (2014). Three-dimensional head-direction coding in the bat brain. Nature 517, 159–164. 10.1038/NATURE14031;TECHMETA.

8. Sauerbrei, B.A., Lubenov, E.V., and Siapas, A.G. (2015). Structured Variability in Purkinje Cell Activity during Locomotion. Neuron 87, 840–852. 10.1016/j.neuron.2015.08.003.

9. Shan, K.Q., Lubenov, E.V., Papadopoulou, M., and Siapas, A.G. (2016). Spatial tuning and brain state account for dorsal hippocampal CA1 activity in a non-spatial learning task. eLife 5, e14321. 10.7554/eLife.14321.

10. Stackman, R.W., and Taube, J.S. (1998). Firing Properties of Rat Lateral Mammillary Single Units: Head Direction, Head Pitch, and Angular Head Velocity. J. Neurosci. 18, 9020. 10.1523/JNEUROSCI.18-21-09020.1998.

11. Ormond, J., and O’Keefe, J. (2022). Hippocampal place cells have goal-oriented vector fields during navigation. Nat. 2022 6077920 607, 741–746. 10.1038/s41586-022-04913-9.

12. Zong, W., Obenhaus, H.A., Skytøen, E.R., Eneqvist, H., de Jong, N.L., Vale, R., Jorge, M.R., Moser, M.-B., and Moser, E.I. (2022). Large-scale two-photon calcium imaging in freely moving mice. Cell 185, 1240–1256.e30. 10.1016/j.cell.2022.02.017.

13. Angelaki, D.E., Ng, J., Abrego, A.M., Cham, H.X., Asprodini, E.K., Dickman, J.D., and Laurens, J. (2020). A gravity-based three-dimensional compass in the mouse brain. Nat. Commun. 11, 1855. 10.1038/s41467-020-15566-5.

14. Davis, P.J., Jones, S.T., and Savelli, F. (2026). Prevalence and modulation of rat off-track head scanning on linear tracks: possible implications for representational and dynamic properties of hippocampal place cells. Neuropsychologia 232, 109539. 10.1016/j.neuropsychologia.2026.109539.

15. Lever, C., Burton, S., and O’Keefe, J. (2006). Rearing on Hind Legs, Environmental Novelty, and the Hippocampal Formation. Rev. Neurosci. 17, 111–134. 10.1515/REVNEURO.2006.17.1-2.111.

16. Monaco, J.D., Rao, G., Roth, E.D., and Knierim, J.J. (2014). Attentive scanning behavior drives one-trial potentiation of hippocampal place fields. Nat. Neurosci. 17, 725–731. 10.1038/nn.3687.

17. Karashchuk, P., Rupp, K.L., Dickinson, E.S., Walling-Bell, S., Sanders, E., Azim, E., Brunton, B.W., and Tuthill, J.C. (2021). Anipose: A toolkit for robust markerless 3D pose estimation. Cell Rep. 36, 109730. 10.1016/J.CELREP.2021.109730.

18. Nath, T., Mathis, A., Chen, A.C., Patel, A., Bethge, M., and Mathis, M.W. (2019). Using DeepLabCut for 3D markerless pose estimation across species and behaviors. Nat. Protoc. 2019 147 14, 2152–2176. 10.1038/s41596-019-0176-0.

19. Schneider, A., Zimmermann, C., Alyahyay, M., Steenbergen, F., Brox, T., and Diester, I. (2022). 3D pose estimation enables virtual head fixation in freely moving rats. Neuron 110, 2080–2093. 10.1016/J.NEURON.2022.04.019.

20. Kabsch, W. (1976). A solution for the best rotation to relate two sets of vectors. Urnissn0567-7394 32, 922–923. 10.1107/S0567739476001873.

21. Aharon, L., Whiteway, M.R., Sikka, K., Lee, K., Wang, Y., Chettih, S., Midler, B., Witten, I.B., Aronov, D., Laboratory, I.B., et al. (2026). Lightning Pose 3D: an uncertainty-aware framework for data-efficient multi-view animal pose estimation. Preprint at bioRxiv, 10.64898/2026.04.20.719731 https://doi.org/10.64898/2026.04.20.719731.

22. Biderman, D., Whiteway, M.R., Hurwitz, C., Greenspan, N., Lee, R.S., Vishnubhotla, A., Warren, R., Pedraja, F., Noone, D., Schartner, M.M., et al. (2024). Lightning Pose: improved animal pose estimation via semi-supervised learning, Bayesian ensembling and cloud-native open-source tools. Nat. Methods 2024 217 21, 1316–1328. 10.1038/s41592-024-02319-1.

23. Joska, D., Clark, L., Muramatsu, N., Jericevich, R., Nicolls, F., Mathis, A., Mathis, M.W., and Patel, A. (2021). AcinoSet: A 3D Pose Estimation Dataset and Baseline Models for Cheetahs in the Wild. Proc. - IEEE Int. Conf. Robot. Autom. 2021-May, 13901–13908. 10.1109/ICRA48506.2021.9561338.

24. Monsees, A., Voit, K.M., Wallace, D.J., Sawinski, J., Charyasz, E., Scheffler, K., Macke, J.H., and Kerr, J.N.D. (2022). Estimation of skeletal kinematics in freely moving rodents. Nat. Methods 2022 1911 19, 1500–1509. 10.1038/s41592-022-01634-9.

25. Zhang, L., Dunn, T., Marshall, J., Olveczky, B., and Linderman, S. (2021). Animal pose estimation from video data with a hierarchical von Mises-Fisher-Gaussian model. 2800–2808.

26. Lefferts, E., Markley, F., and Shuster, M. (1982). Kalman filtering for spacecraft attitude estimation. In 20th Aerospace Sciences Meeting (American Institute of Aeronautics and Astronautics). 10.2514/6.1982-70.

27. Solà, J. (2017). Quaternion kinematics for the error-state Kalman filter.

28. Marshall, J.D., Aldarondo, D., Wang, W., Ölveczky, B.P., and Dunn, T. (2021). Rat 7M. 10.6084/m9.figshare.c.5295370.v3.

29. Bell, B.M., and Cathey, F.W. (1993). The iterated Kalman filter update as a Gauss-Newton method. IEEE Trans. Autom. Control 38, 294–297. 10.1109/9.250476.

30. Laan, N. van der, Cohen, M., Arsenault, J., and Forbes, J.R. (2020). The Invariant Rauch-Tung-Striebel Smoother. IEEE Robot. Autom. Lett. 5, 5067–5074. 10.1109/LRA.2020.3005132.

31. Rauch, H.E., Tung, F., and Striebel, C.T. (1965). Maximum likelihood estimates of linear dynamic systems. AIAA J. 3, 1445–1450. 10.2514/3.3166.

32. Newman, J.P., Zhang, J., Cuevas-López, A., Miller, N.J., Honda, T., van der Goes, M.-S.H., Leighton, A.H., Carvalho, F., Lopes, G., Lakunina, A., et al. (2025). ONIX: a unified open-source platform for multimodal neural recording and perturbation during naturalistic behavior. Nat. Methods 22, 187–192. 10.1038/s41592-024-02521-1.

33. Potokar, E.R., Beard, R.W., and Mangelson, J.G. (2024). An Introduction to the Invariant Extended Kalman Filter [Lecture Notes]. IEEE Control Syst. 44, 50–71. 10.1109/MCS.2024.3466488.

34. Alberto Borghese, N., and Cerveri, P. (2000). Calibrating a video camera pair with a rigid bar. Pattern Recognit. 33, 81–95. 10.1016/S0031-3203(99)00033-3.

35. Theriault, D.H., Fuller, N.W., Jackson, B.E., Bluhm, E., Evangelista, D., Wu, Z., Betke, M., and Hedrick, T.L. (2014). A protocol and calibration method for accurate multi-camera field videography. J. Exp. Biol. 217, 1843–1848. 10.1242/jeb.100529.

36. Lee, S.-E., Nishino, K., and Nobuhara, S. (2025). SteerPose: Simultaneous Extrinsic Camera Calibration and Matching from Articulation. Preprint at arXiv, 10.48550/arXiv.2506.01691 https://doi.org/10.48550/arXiv.2506.01691.

## References

1. Dunn, T.W., Marshall, J.D., Severson, K.S., Aldarondo, D.E., Hildebrand, D.G.C., Chettih, S.N., Wang, W.L., Gellis, A.J., Carlson, D.E., Aronov, D., et al. (2021). Geometric deep learning enables 3D kinematic profiling across species and environments. Nature Methods 2021 18:5 18, 564–573. 10.1038/s41592-021-01106-6.

2. Solà, J. (2017). Quaternion kinematics for the error-state Kalman filter. 10.48550/arXiv.1711.02508.

3. Oshman, Y., and Markley, F.L. (1999). Sequential Attitude and Attitude-Rate Estimation Using Integrated-Rate Parameters. Journal of Guidance, Control, and Dynamics 22, 385–394. 10.2514/2.4404.

4. Welch, G., and Bishop, G. (1997). SCAAT: Incremental tracking with incomplete information. In Proceedings of the 24th annual conference on Computer graphics and interactive techniques SIGGRAPH ‘97. (ACM Press/Addison-Wesley Publishing Co.), pp. 333–344. 10.1145/258734.258876.

5. Bradski, G. (2000). The OpenCV Library. Dr. Dobb’s Journal of Software Tools.

6. Meyer, A.F., Poort, J., O’Keefe, J., Sahani, M., and Linden, J.F. (2018). A Head-Mounted Camera System Integrates Detailed Behavioral Monitoring with Multichannel Electrophysiology in Freely Moving Mice. Neuron 100, 46–60. 10.1016/J.NEURON.2018.09.020.

7. Bell, B.M., and Cathey, F.W. (1993). The iterated Kalman filter update as a Gauss-Newton method. IEEE Transactions on Automatic Control 38, 294–297. 10.1109/9.250476.

8. He, D., Xu, W., and Zhang, F. (2021). Kalman Filters on Differentiable Manifolds. 10.48550/arXiv.2102.03804.

9. Rauch, H.E., Tung, F., and Striebel, C.T. (1965). Maximum likelihood estimates of linear dynamic systems. AIAA Journal 3, 1445–1450. 10.2514/3.3166.

10. Laan, N. van der, Cohen, M., Arsenault, J., and Forbes, J.R. (2020). The Invariant Rauch-Tung-Striebel Smoother. IEEE Robotics and Automation Letters 5, 5067–5074. 10.1109/LRA.2020.3005132.

11. Biderman, D., Whiteway, M.R., Hurwitz, C., Greenspan, N., Lee, R.S., Vishnubhotla, A., Warren, R., Pedraja, F., Noone, D., Schartner, M.M., et al. (2024). Lightning Pose: Improved animal pose estimation via semi-supervised learning, Bayesian ensembling and cloudnative open-source tools. Nature Methods 2024 21:7 21, 1316–1328. 10.1038/s41592-024-02319-1.

12. Karashchuk, P., Rupp, K.L., Dickinson, E.S., Walling-Bell, S., Sanders, E., Azim, E., Brunton, B.W., and Tuthill, J.C. (2021). Anipose: A toolkit for robust markerless 3D pose estimation. Cell Reports 36, 109730. 10.1016/J.CELREP.2021.109730.

13. Aharon, L., Whiteway, M.R., Sikka, K., Lee, K., Wang, Y., Chettih, S., Midler, B., Witten, I.B., Aronov, D., Laboratory, I.B., et al. (2026). Lightning Pose 3D: An uncertainty-aware framework for data-efficient multi-view animal pose estimation. 10.64898/2026.04.20.719731.

