## Supplementary Materials for "Reliable 3-D Head Pose from Multi-View Keypoint Detections"

### Supplemental Methods

This section gives the quaternion conventions and Jacobians used by EiMEKS, gives the iterated measurement update and the smoother in full, derives the closed forms quoted in the main text, gives the derivatives of the rotation matrix used in the observation Jacobians, and summarizes the full procedure as Algorithm S1. Notation follows the main text: the state vector is $x = \begin{bmatrix} p^\top & v^\top & \delta\theta^\top & \delta\omega^\top \end{bmatrix}^\top$, with nominal states $q_n$ and $\omega_n$, attitude $q = q_n \circ \exp(\delta\theta)$, and angular velocity $\omega = \omega_n + \delta\omega$.

#### Quaternion conventions

Quaternions follow the Hamilton convention and are written scalar first, $q = (q_w, q_x, q_y, q_z) = (q_w, q_v)$[1]. Throughout, $\exp(\cdot)$ and $\log(\cdot)$ act on rotation vectors rather than on quaternions. Writing $\exp_{\mathbb{H}}(\cdot)$ for the exponential of a quaternion, $\exp_{\mathbb{H}}\big((0, v)\big) = \big(\cos\|v\|,\ \frac{v}{\|v\|}\sin\|v\|\big)$ for a pure quaternion, we denote by $\exp(\cdot)$ its composition with the hat operator $\phi^\wedge = (0, \frac{\phi}{2})$, which maps a rotation vector $\phi \in \mathbb{R}^3$ to a pure quaternion: $\exp(\phi) = \exp_{\mathbb{H}}(\phi^\wedge)$. This is the map written Exp by Solà et al. 2021[2]. Similarly, $\log(\cdot)$ denotes the quaternion logarithm followed by the vee operator, the inverse of the hat operator, so that it returns a rotation vector. The exponential map from a rotation vector to a unit quaternion is therefore

$$\exp(\phi) = \begin{cases} \left(\cos\frac{\|\phi\|}{2},\ \frac{\phi}{\|\phi\|}\sin\frac{\|\phi\|}{2}\right), & \|\phi\| > 0, \\ (1, 0, 0, 0), & \|\phi\| = 0, \end{cases} \tag{S1}$$

with $\exp(\phi) \approx (1, \frac{\phi}{2})$ for $\|\phi\| \ll 1$. Its Jacobian is

$$\frac{\partial \exp}{\partial \phi} = \begin{bmatrix} -\frac{1}{2\|\phi\|}\sin\big(\frac{\|\phi\|}{2}\big)\,\phi^\top \\ \frac{1}{\|\phi\|}\sin\big(\frac{\|\phi\|}{2}\big)\,\mathbf{I}_3 + \frac{\|\phi\|\cos(\|\phi\|/2) - 2\sin(\|\phi\|/2)}{2\|\phi\|^3}\,\phi\,\phi^\top \end{bmatrix}, \tag{S2}$$

which tends to $\begin{bmatrix} \mathbf{0}_{3\times 1} & \frac{1}{2}\mathbf{I}_3 \end{bmatrix}^\top$ as $\phi \to 0$. The logarithm $\log(\cdot)$ is the inverse of $\exp(\cdot)$, extended continuously at the identity. For a unit quaternion with $q_w \geq 0$ (the sign of $q$ chosen to give the shortest rotation), $n = \|q_v\|$ and $\theta = 2\,\mathrm{atan2}(n, q_w)$,

$$\log(q) = \frac{\theta}{n}\,q_v, \qquad \frac{\partial \log}{\partial q} = \begin{bmatrix} -2\,q_v & \frac{\theta}{n}\,\mathbf{I}_3 + \big(2q_w - \frac{\theta}{n}\big)\frac{q_v q_v^\top}{n^2} \end{bmatrix}, \tag{S3}$$

which tends to $\begin{bmatrix} \mathbf{0}_{3\times 1} & 2\mathbf{I}_3 \end{bmatrix}$ at the identity. Left multiplication by $q$ is linear, $q \circ r = L(q)\,r$, with

$$L(q) = \begin{bmatrix} q_w & -q_x & -q_y & -q_z \\ q_x & q_w & -q_z & q_y \\ q_y & q_z & q_w & -q_x \\ q_z & -q_y & q_x & q_w \end{bmatrix}, \tag{S4}$$

so that $\partial(q \circ r)/\partial r = L(q)$ and $L(a)L(b) = L(a \circ b)$.

#### Reset and its Jacobian

Here we derive the attitude block of the reset Jacobian $G$. The reset expresses the state relative to the nominal states updated by a reference error $\delta x^* = (\delta\theta^*, \delta\omega^*)$:

$$g(x, \delta x^*) = \begin{bmatrix} p \\ v \\ \log\big(\exp(\delta\theta^*)^{-1} \circ \exp(\delta\theta)\big) \\ \delta\omega - \delta\omega^* \end{bmatrix}. \tag{S5}$$

With $\delta x^*$ set to the estimated error $\bar{\delta x}$, $g$ returns zero error states, and $G$ is the Jacobian of $g$ with respect to $x$ at $\bar{x}$. Its position, velocity and angular-velocity blocks are the identity. For the attitude block, the argument of log is the identity quaternion at $\delta\theta = \bar{\delta\theta}$, where $\partial \log / \partial q = \begin{bmatrix} \mathbf{0}_{3\times 1} & 2\mathbf{I}_3 \end{bmatrix}$ exactly, so the chain rule gives

$$\left. \frac{\partial}{\partial \delta\theta} \log\big(\exp(\bar{\delta\theta})^{-1} \circ \exp(\delta\theta)\big) \right|_{\delta\theta = \bar{\delta\theta}} = \begin{bmatrix} \mathbf{0}_{3\times 1} & 2\mathbf{I}_3 \end{bmatrix} L\big(\exp(\bar{\delta\theta})^{-1}\big) \left. \frac{\partial \exp}{\partial \phi} \right|_{\bar{\delta\theta}}. \tag{S6}$$

#### Iterated measurement update

Because the observation model is strongly nonlinear in attitude, a single linearization about the predicted state can be inaccurate when the prior is far from the measurements, for example after an occlusion. We therefore use the iterated EKF update, which applies Gauss–Newton iterations to find the maximum a posteriori (MAP) estimate of the state at frame $i$ given its prior $\mathcal{N}(\bar{x}_{i|i-1}, P_{i|i-1})$ and the measurements $y_i$[3], adapted to error-state filters following He et al 2021[4]. The full procedure is summarized in Algorithm S1.

At iteration $k$, let $\hat{q}_{n,i}^{(k)}$ and $\hat{\omega}_{n,i}^{(k)}$ denote the current nominal states and $\hat{x}_i^{(k)}$ the current estimate, whose error states are zero after each reset; all are initialized at the prediction. The prior describes errors relative to the predicted nominal states $q_{n,i}$ and $\omega_{n,i}$, whereas the measurements are evaluated relative to the current ones. Writing the same attitude relative to either nominal, $q_{n,i} \circ \exp(\delta\theta_{i|i-1}) = \hat{q}_{n,i}^{(k)} \circ \exp(\delta\theta_i^{(k)})$, and linearizing about the current estimate gives

$$\begin{gathered} \delta\theta_{i|i-1} \approx \log\big(q_{n,i}^{-1} \circ \hat{q}_{n,i}^{(k)}\big) + J_i^{(k)} \, \delta\theta_i^{(k)}, \\ J_i^{(k)} = \left. \frac{\partial}{\partial \delta\theta_i^{(k)}} \log\big(q_{n,i}^{-1} \circ \hat{q}_{n,i}^{(k)} \circ \exp(\delta\theta_i^{(k)})\big) \right|_{\delta\theta_i^{(k)} = 0}, \end{gathered} \tag{S7}$$

with $J_i^{(k)}$ evaluated as described below, while $\delta\omega_{i|i-1} = \hat{\omega}_{n,i}^{(k)} + \delta\omega_i^{(k)} - \omega_{n,i}$ holds exactly and $p$ and $v$ carry over unchanged. Expressed relative to the current nominal states, the prior therefore has mean and covariance

$$\bar{x}_i^{(k)} = \begin{bmatrix} \bar{p}_{i|i-1} \\ \bar{v}_{i|i-1} \\ -{J_i^{(k)}}^{-1} \log\big(q_{n,i}^{-1} \circ \hat{q}_{n,i}^{(k)}\big) \\ \omega_{n,i} - \hat{\omega}_{n,i}^{(k)} \end{bmatrix}, \qquad P_i^{(k)} = {\mathcal{J}_i^{(k)}}^{-1} P_{i|i-1} \, {\mathcal{J}_i^{(k)}}^{-\top}, \tag{S8}$$

where $\mathcal{J}_i^{(k)}$ is the identity except for its attitude block $J_i^{(k)}$. With the observation model also linearized about the current estimate, $H_i^{(k)} = \partial h / \partial x$, each iteration minimizes the negative log posterior

$$\tilde{x}_i^{(k)} = \arg\min_x \left\| y_i - h\big(\hat{x}_i^{(k)}, \hat{q}_{n,i}^{(k)}, \hat{\omega}_{n,i}^{(k)}\big) - H_i^{(k)} \big(x - \hat{x}_i^{(k)}\big) \right\|_{R_i}^2 + \big\| x - \bar{x}_i^{(k)} \big\|_{P_i^{(k)}}^2, \tag{S9}$$

where $\|a\|_{\Sigma}^{2} = a^{\top}\Sigma^{-1}a$ and $R_i$ is the measurement noise covariance. Both terms are quadratic in $x$, so the minimizer takes the Kalman form

$$K_i^{(k)} = P_i^{(k)} H_i^{(k)\top} \big( H_i^{(k)} P_i^{(k)} H_i^{(k)\top} + R_i \big)^{-1}, \tag{S10}$$

$$\tilde{x}_i^{(k)} = \bar{x}_i^{(k)} + K_i^{(k)} \Big( y_i - h\big(\hat{x}_i^{(k)}, \hat{q}_{n,i}^{(k)}, \hat{\omega}_{n,i}^{(k)}\big) - H_i^{(k)} \big(\bar{x}_i^{(k)} - \hat{x}_i^{(k)}\big) \Big). \tag{S11}$$

The next iterate is obtained by resetting $\tilde{x}_i^{(k)}$, which updates the nominal states. On the first iteration the current estimate is the prediction, so the first iteration is the standard EKF update. Iterations stop when $\|\tilde{x}_i^{(k)} - \hat{x}_i^{(k)}\| < \epsilon$ or after $n_{\text{iter}}$ iterations ($\epsilon = 10^{-6}$ and $n_{\text{iter}} = 201$ in this study). The posterior takes its mean and nominal states from the final iterate and its covariance from the final linearization, $P_{i|i} = \big(\mathbf{I} - K_i^{(k)} H_i^{(k)}\big) P_i^{(k)}$.

#### Evaluating $J_i^{(k)}$

By the chain rule, the Jacobian $J_i^{(k)}$ in (S7) is

$$J_i^{(k)} = \left. \frac{\partial \log}{\partial q} \right|_{q_{n,i}^{-1} \circ \hat{q}_{n,i}^{(k)}} L\big(q_{n,i}^{-1} \circ \hat{q}_{n,i}^{(k)}\big) \left. \frac{\partial \exp}{\partial \phi} \right|_{0}, \tag{S12}$$

which is the form evaluated in our implementation.

#### Smoothing

After the forward pass, a backward Rauch–Tung–Striebel (RTS) pass[5] refines each filtered estimate using all later measurements. As in the measurement update, estimates at consecutive frames are expressed relative to different nominal states, so the backward pass follows the multiplicative RTS smoother as formulated by[6], in which differences between estimates are taken in the tangent space of the predicted estimate and corrections are applied through the exponential map. Let $q_{n,i|i}$, $\omega_{n,i|i}$ and $q_{n,i|N}$, $\omega_{n,i|N}$ denote the nominal states of the filtered and smoothed estimates at frame $i$, and $q_{n,i+1}$, $\omega_{n,i+1}$ the predicted nominal states at frame $i+1$. For $i = N-1, \ldots, 1$, the difference between the smoothed and predicted estimates at frame $i+1$, relative to the predicted nominal states, is

$$\Delta_{i+1} = \begin{bmatrix} \bar{p}_{i+1|N} - \bar{p}_{i+1|i} \\ \bar{v}_{i+1|N} - \bar{v}_{i+1|i} \\ \log\big(q_{n,i+1}^{-1} \circ q_{n,i+1|N}\big) \\ \omega_{n,i+1|N} - \omega_{n,i+1} \end{bmatrix}, \tag{S13}$$

and the smoothed estimate at frame $i$ is

$$C_i = P_{i|i} F_{i+1}^{\top} P_{i+1|i}^{-1}, \qquad \tilde{x}_i = \bar{x}_{i|i} + C_i \, \Delta_{i+1}, \qquad P_{i|N} = P_{i|i} + C_i \big(P_{i+1|N} - P_{i+1|i}\big) C_i^{\top}, \tag{S14}$$

after which the correction is absorbed into $q_{n,i|i}$ and $\omega_{n,i|i}$ by the reset to give $\bar{x}_{i|N}$, $q_{n,i|N}$ and $\omega_{n,i|N}$. As is common, the change of tangent space is neglected in the covariance update. The recursion is initialized with the filtered estimate at the final frame.

#### Derivatives of the rotation matrix

The observation Jacobians use the entrywise derivatives of the rotation matrix $D(q)$ of the main text with respect to the components of $q$, collected as

$$D'(q) = \begin{bmatrix} \frac{\partial D}{\partial q_w} & \frac{\partial D}{\partial q_x} & \frac{\partial D}{\partial q_y} & \frac{\partial D}{\partial q_z} \end{bmatrix} \in \mathbb{R}^{3 \times 12}, \tag{S15}$$

with $\frac{\partial D}{\partial q_w} = 2[q_v]_\times$ and

$$\begin{gathered}
\frac{\partial D}{\partial q_x} = 2 \begin{bmatrix} 0 & q_y & q_z \\ q_y & -2q_x & -q_w \\ q_z & q_w & -2q_x \end{bmatrix}, \quad \frac{\partial D}{\partial q_y} = 2 \begin{bmatrix} -2q_y & q_x & q_w \\ q_x & 0 & q_z \\ -q_w & q_z & -2q_y \end{bmatrix}, \\
\frac{\partial D}{\partial q_z} = 2 \begin{bmatrix} -2q_z & -q_w & q_x \\ q_w & -2q_z & q_y \\ q_x & q_y & 0 \end{bmatrix}.
\end{gathered} \tag{S16}$$

For a point $m$, $\partial\big(D(q)\, m\big)/\partial q = D'(q)\,(\mathbf{I}_4 \otimes m)$.

#### Algorithm

Algorithm S1 summarizes the forward (filtering) and backward (smoothing) passes, including the masking of rejected sub-observations described in Outlier Rejection. Rejected sub-observations have their residuals and Jacobian rows set to zero and unit variance on the diagonal of the innovation covariance, which removes their influence while keeping array shapes fixed for compiled code.

**Algorithm S1** iMEKS: Iterative Multiplicative Extended Kalman Smoother

**Require:** Initial state vector $x_{0|0}$, covariance $P_{0|0}$, nominal states $q_{n,0|0}$ and $\omega_{n,0|0}$, process noise $\{Q_i\}_{i=1}^{N}$, measurement noise $\{R_i\}_{i=1}^{N}$, observations $\{y_i\}_{i=1}^{N}$, timestamps $\{t_i\}_{i=1}^{N}$

**Ensure:** Smoothed states $\{x_{i|N}, q_{n,i|N}, \omega_{n,i|N}, P_{i|N}\}_{i=1}^{N}$

```
Forward pass (filtering):
$\Delta t \leftarrow 0$
for $i = 1$ to $N$ do
    $x_{i|i-1} \leftarrow f(x_{i-1|i-1}, q_{n,i-1|i-1}, \omega_{n,i-1|i-1}, \Delta t)$
    $q_{n,i}, \omega_{n,i} \leftarrow \text{UpdateNominals}(q_{n,i-1|i-1}, \omega_{n,i-1|i-1})$
    $P_{i|i-1} \leftarrow F_i P_{i-1|i-1} F_i^\top + Q_i$
    $\mathcal{M}_i \leftarrow$ valid sub-observations in $y_i$
    if outlier rejection enabled then
        $d^2 \leftarrow \begin{bmatrix} d_1^2 & \cdots & d_{n_{\text{obs}}}^2 \end{bmatrix}^\top$    ▷ vs. prior at $x_{i|i-1}$
        $\mathcal{M}_i \leftarrow \mathcal{M}_i \odot (d^2 < d_{\text{thresh}}^2)$
    end if
    $D_i \leftarrow \text{diag}(\mathcal{M}_i)$    ▷ masking keeps array shapes fixed
    $\hat{x}, \hat{q}_n, \hat{\omega}_n \leftarrow x_{i|i-1}, q_{n,i}, \omega_{n,i}$
    for $k = 1$ to $n_{\text{iter}}$ do
        $\mathcal{J} \leftarrow \left.\frac{\partial \log}{\partial q}\right|_{q_{n,i}^{-1} \circ \hat{q}_n} L\left(q_{n,i}^{-1} \circ \hat{q}_n\right) \left.\frac{\partial \exp}{\partial \phi}\right|_{0}$
        $\bar{x} \leftarrow$ prior mean relative to $\hat{q}_n, \hat{\omega}_n$    ▷ main text
        $P \leftarrow \mathcal{J}^{-1} P_{i|i-1} \mathcal{J}^{-\top}$
        $H \leftarrow D_i \left.\frac{\partial h}{\partial x}\right|_{(\hat{x}, \hat{q}_n, \hat{\omega}_n)}$    ▷ zero rows of rejected sub-observations
        $S \leftarrow H P H^\top + D_i R_i D_i + (\mathbf{I} - D_i)$
        $r \leftarrow D_i \left(y_i - h(\hat{x}, \hat{q}_n, \hat{\omega}_n)\right)$
        $K \leftarrow P H^\top S^{-1}$
        $\tilde{x} \leftarrow \bar{x} + K \left(r - H(\bar{x} - \hat{x})\right)$    ▷ Gauss–Newton step
        $\hat{q}_n, \hat{\omega}_n \leftarrow \text{AbsorbNominals}(\tilde{x}, \hat{q}_n, \hat{\omega}_n)$
        $s \leftarrow \|\tilde{x} - \hat{x}\|, \quad \hat{x} \leftarrow g(\tilde{x}, \tilde{\delta x})$    ▷ reset; $\tilde{\delta x}$: error states of $\tilde{x}$
        if $s < \epsilon$ then
            break
        end if
    end for
    $x_{i|i}, q_{n,i|i}, \omega_{n,i|i} \leftarrow \hat{x}, \hat{q}_n, \hat{\omega}_n$
    $P_{i|i} \leftarrow (\mathbf{I} - K H) P$    ▷ final linearization
    $P_{i|i} \leftarrow \frac{1}{2}(P_{i|i} + P_{i|i}^\top)$
    if $i < N$ then
        $\Delta t \leftarrow t_{i+1} - t_i$
    end if
end for

Backward pass (RTS smoothing):
$x_{N|N}, q_{n,N|N}, \omega_{n,N|N}, P_{N|N}$ from the forward pass
for $i = N - 1$ down to $1$ do
    $C_i \leftarrow P_{i|i} F_{i+1}^\top P_{i+1|i}^{-1}$
    $\Delta \leftarrow$ smoothed minus predicted estimate at $i + 1$    ▷ main text
    $\tilde{x} \leftarrow x_{i|i} + C_i \Delta$
    $q_{n,i|N}, \omega_{n,i|N} \leftarrow \text{AbsorbNominals}(\tilde{x}, q_{n,i|i}, \omega_{n,i|i})$
    $x_{i|N} \leftarrow g(\tilde{x}, \tilde{\delta x})$    ▷ reset
    $P_{i|N} \leftarrow P_{i|i} + C_i (P_{i+1|N} - P_{i+1|i}) C_i^\top$
end for
```

### References


1. Solà, J. (2017). Quaternion kinematics for the error-state Kalman filter. https://doi.org/10.48550/arXiv.1711.02508.

2. Solà, J., Deray, J., and Atchuthan, D. (2021). A micro Lie theory for state estimation in robotics. https://doi.org/10.48550/arXiv.1812.01537.

3. Bell, B.M., and Cathey, F.W. (1993). The iterated Kalman filter update as a Gauss-Newton method. IEEE Trans. Autom. Control *38*, 294–297. https://doi.org/10.1109/9.250476.

4. He, D., Xu, W., and Zhang, F. (2021). Kalman Filters on Differentiable Manifolds. https://doi.org/10.48550/arXiv.2102.03804.

5. Rauch, H.E., Tung, F., and Striebel, C.T. (1965). Maximum likelihood estimates of linear dynamic systems. AIAA J. *3*, 1445–1450. https://doi.org/10.2514/3.3166.

6. Laan, N. van der, Cohen, M., Arsenault, J., and Forbes, J.R. (2020). The Invariant Rauch-Tung-Striebel Smoother. IEEE Robot Autom Lett *5*, 5067–5074. https://doi.org/10.1109/LRA.2020.3005132.

### Supplemental Tables

**Supplemental Table 1: EiMEKS error comparisons stratified by number of cameras.**

| Metric | # Cameras | Reference Algorithm | Median Ratio | N | log10(p) | log10( p(Holm) ) |
| --- | --- | --- | --- | --- | --- | --- |
| Position | 2 | Anipose | 1.773 | 15 | -3.52 | -2.52 |
| | 2 | EKS | 2.073 | 15 | -4.21 | -3.10 |
| | 2 | iMEKS | 1.169 | 15 | -1.26 | -0.35 |
| | 2 | mvEKS | 1.374 | 15 | -4.21 | -3.10 |
| | 3 | Anipose | 1.829 | 20 | -5.72 | -4.52 |
| | 3 | EKS | 4.200 | 20 | -5.72 | -4.52 |
| | 3 | iMEKS | 1.240 | 20 | -4.20 | -3.10 |
| | 3 | mvEKS | 1.457 | 20 | -5.72 | -4.52 |
| | 4 | Anipose | 1.475 | 15 | -1.08 | -0.35 |
| | 4 | EKS | 6.105 | 15 | -1.99 | -1.03 |
| | 4 | iMEKS | 1.237 | 15 | -1.02 | -0.35 |
| | 4 | mvEKS | 1.343 | 15 | -1.08 | -0.35 |
| | 5 | Anipose | 1.472 | 5 | -1.20 | -0.35 |
| | 5 | EKS | 6.915 | 5 | -1.20 | -0.35 |
| | 5 | iMEKS | 1.218 | 5 | -1.20 | -0.35 |
| | 5 | mvEKS | 1.379 | 5 | -1.20 | -0.35 |
| | 6 | Anipose | 1.448 | 1 | - | - |
| | 6 | EKS | 7.614 | 1 | - | - |
| | 6 | iMEKS | 1.214 | 1 | - | - |
| | 6 | mvEKS | 1.332 | 1 | - | - |
| Attitude | 2 | Anipose | 2.299 | 15 | -4.21 | -3.14 |
| | 2 | EKS | 2.753 | 15 | -4.21 | -3.14 |
| | 2 | iMEKS | 1.250 | 15 | -2.47 | -1.78 |
| | 2 | mvEKS | 1.941 | 15 | -4.21 | -3.14 |
| | 3 | Anipose | 1.963 | 20 | -5.72 | -4.52 |
| | 3 | EKS | 5.326 | 20 | -5.72 | -4.52 |

| | | | | | | |
|---|---|---|---|---|---|---|
| | 3 | iMEKS | 1.366 | 20 | -5.42 | -4.30 |
| | 3 | mvEKS | 1.699 | 20 | -5.72 | -4.52 |
| | 4 | Anipose | 1.617 | 15 | -3.91 | -3.01 |
| | 4 | EKS | 6.198 | 15 | -4.21 | -3.14 |
| | 4 | iMEKS | 1.345 | 15 | -3.37 | -2.59 |
| | 4 | mvEKS | 1.423 | 15 | -3.52 | -2.67 |
| | 5 | Anipose | 1.449 | 5 | -1.20 | -0.60 |
| | 5 | EKS | 6.866 | 5 | -1.20 | -0.60 |
| | 5 | iMEKS | 1.245 | 5 | -1.20 | -0.60 |
| | 5 | mvEKS | 1.358 | 5 | -1.20 | -0.60 |
| | 6 | Anipose | 1.376 | 1 | - | - |
| | 6 | EKS | 7.368 | 1 | - | - |
| | 6 | iMEKS | 1.231 | 1 | - | - |
| | 6 | mvEKS | 1.289 | 1 | - | - |

**Metric,** type of errors considered in the comparison (i.e. position or attitude)

**# Cameras,** number of cameras in the subsets considered for comparison

**Reference Algorithm,** method whose errors were compared to those of EiMEKS

**Median Ratio,** median of the per-subset ratios of mean EiMEKS errors across time to those of the reference algorithms

**N,** number of camera subsets in the comparison

**log10(p),** un-corrected p-values from a two-sided Wilcoxon signed-rank test on the log mean errors

**log10( p(Holm) ),** Holm corrected p-values

**Supplemental Table 2: Log10 P-values from post-hoc Nemenyi tests applied to errors on labeled contentious frames in the LED dataset**

| Metric | Algorithm | Reference Algorithm | | | | | |
| --- | --- | --- | --- | --- | --- | --- | --- |
| Attitude | | *EKS* | *Anipose* | *mvEKS* | *iMEKS* | *EiMEKS* | *iMEKS+Acc* |
| | *Anipose* | **<-15.65** | | | | | |
| | *mvEKS* | **<-15.65** | -0.01 | | | | |
| | *iMEKS* | **<-15.65** | 0.00 | -0.01 | | | |
| | *EiMEKS* | **<-15.65** | **-13.12** | **<-15.65** | **-12.95** | | |
| | *iMEKS+Acc* | **<-15.65** | **<-15.65** | **<-15.65** | **<-15.65** | **-1.61** | |
| | *EiMEKS+Acc* | **<-15.65** | **<-15.65** | **<-15.65** | **<-15.65** | **-8.35** | **-1.59** |
| Position | | *EKS* | *Anipose* | *mvEKS* | *iMEKS* | *EiMEKS* | *iMEKS+Acc* |
| | *Anipose* | **<-15.65** | | | | | |
| | *mvEKS* | **<-15.65** | **-3.05** | | | | |
| | *iMEKS* | **<-15.65** | **-1.39** | -0.03 | | | |
| | *EiMEKS* | **<-15.65** | **<-15.65** | **-11.64** | **-15.35** | | |
| | *iMEKS+Acc* | **<-15.65** | **<-15.65** | **-10.64** | **-14.22** | 0.00 | |
| | *EiMEKS+Acc* | **<-15.65** | **<-15.65** | **<-15.65** | **<-15.65** | **-5.32** | **-6.06** |

Bold entries indicate comparisons where the row algorithm has significantly lower error than the column algorithm

**Supplementary Table 3: Number of frames included per-cell in the pairwise comparisons depicted in Figure 3g**

| | EKS | Anipose | mvEKS | iMEKS | EiMEKS | iMEKS+Acc | EiMEKS+Acc |
| --- | --- | --- | --- | --- | --- | --- | --- |
| **EKS** | 0 | 398 | 324 | 399 | 398 | 387 | 389 |
| **Anipose** | 398 | 0 | 80 | 99 | 95 | 79 | 82 |
| **mvEKS** | 324 | 80 | 0 | 67 | 46 | 36 | 40 |
| **iMEKS** | 399 | 99 | 67 | 0 | 34 | 29 | 35 |
| **EiMEKS** | 398 | 95 | 46 | 34 | 0 | 21 | 24 |
| **iMEKS+Acc** | 387 | 79 | 36 | 29 | 21 | 0 | 3 |
| **EiMEKS+Acc** | 389 | 82 | 40 | 35 | 24 | 3 | 0 |

**Supplementary Table 4: Log10 P-values from post-hoc Nemenyi test applied to errors on labeled contentious frames in the degu dataset**

| Metric | Algorithm | Reference Algorithm | | | |
| --- | --- | --- | --- | --- | --- |
| Attitude | | *EKS* | *Anipose* | *mvEKS* | *iMEKS* |
| | *Anipose* | **-5.26** | | | |
| | *mvEKS* | **-2.04** | -0.38 | | |
| | *iMEKS* | **-2.84** | -0.13 | -0.01 | |
| | *EiMEKS* | **-7.75** | -0.07 | **-1.31** | -0.77 |
| Position | | *EKS* | *Anipose* | *mvEKS* | *iMEKS* |
| | *Anipose* | **-1.86** | | | |
| | *mvEKS* | **-14.48** | **-5.26** | | |
| | *iMEKS* | **-5.35** | -0.49 | -1.80 | |
| | *EiMEKS* | **<-15.65** | **-9.28** | -0.28 | **-4.53** |

Bold entries indicate comparisons where the row algorithm has significantly lower error than the column algorithm

### Supplemental Figures

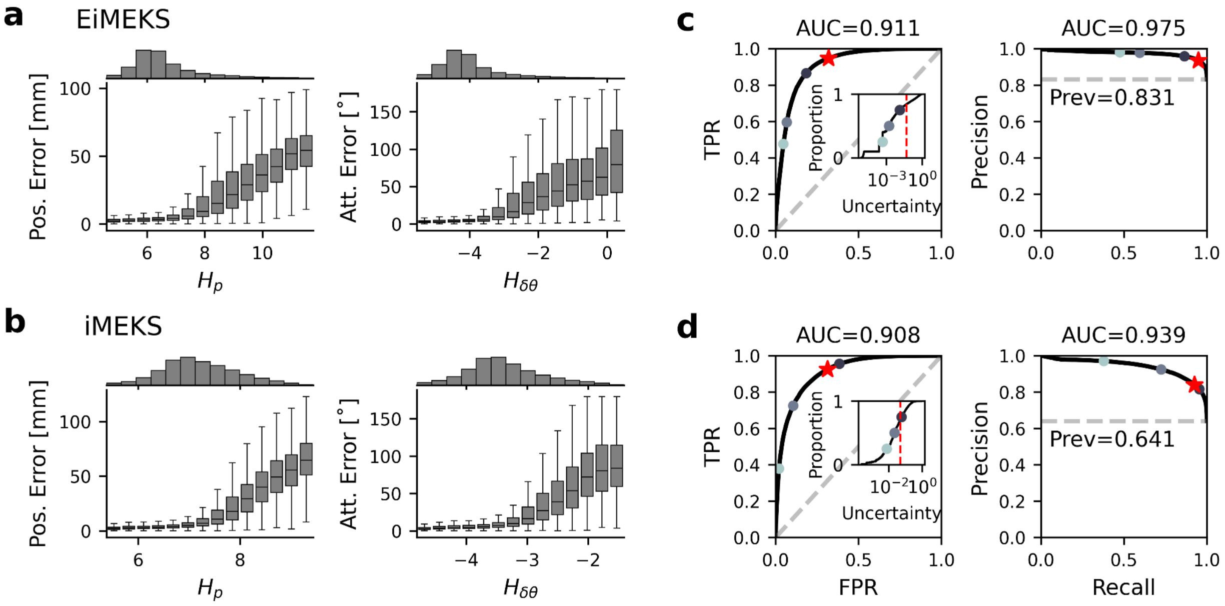


**Figure S1: Relationship between posterior uncertainty and pose error, and evaluation of confidence scores on Rat 7M.** Pose estimates from all six cameras were pooled across the held-out evaluation frames of all 7 Rat 7M recordings, for EiMEKS (top row) and iMEKS (bottom row). **a-b**, Distributions of the differential entropy of the marginal posterior over position ($H_p$, left) and attitude ($H_{\delta\theta}$, right) (histograms, top; log-scaled counts), and distributions of the corresponding position and attitude errors within each entropy bin (box plots, bottom). **c-d**, Receiver operating characteristic (ROC, left) and precision–recall (right) curves for identifying accurate frames (position error < 10 mm and attitude error < 30°) from confidence scores. The confidence score of each frame is the smaller of the posterior probabilities that its position and attitude errors fall within these tolerances (see Methods). Ties among frames whose scores saturated at 1 were broken by the largest posterior eigenvalue relative to the tolerance. The area under each curve (AUC) is given above each panel. Gray dashed lines indicate chance performance: the diagonal for the ROC curve and the prevalence of accurate frames for the precision–recall curve. Red stars mark the confidence threshold used throughout (0.95), and dots mark the 25th, 50th, and 75th percentiles of confidence scores (dark to light). Insets: empirical cumulative distribution of uncertainty (1 − confidence; log scale), with the same percentiles and threshold (red dashed line) marked.

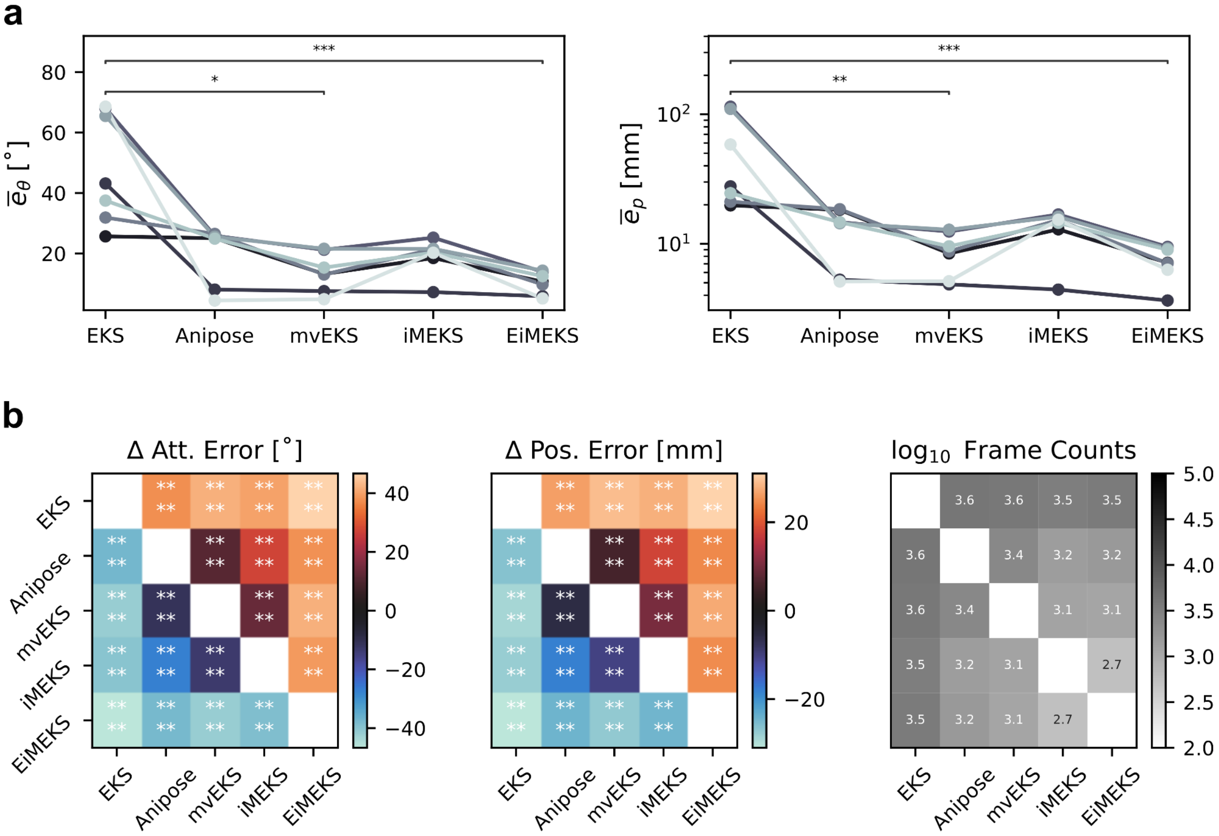


**Figure S2: Rat 7M pose errors across recordings. a,** Mean attitude (left) and position (right) errors for each method, computed separately for each of the 7 recordings using all six cameras. Left: all frames. Right: high-confidence frames only. Stars indicate significant differences between pairs of methods in Nemenyi post hoc tests across all pairs, following Friedman tests performed separately for each panel (n = 7 recordings; $*p < 0.05$, $**p < 0.01$, $***p < 0.001$, $****p < 0.0001$, Friedman test, position: $Q = 21.943$, $p < 0.001$ ; attitude: $Q = 21.829$ , $p < 0.001$). **b** Pairwise comparisons on frames of significant disagreement. For each pair of methods, frames on which their estimates differed by more than 30 mm in position or 45° in attitude were selected, requiring a confidence score above 0.95 for any EiMEKS variant in the pair. Selected frames were separated by more than 5 s within each recording and pooled across all 7 recordings. Heatmap cells show the median paired difference in attitude (left) and position (center) error between the row and column methods (row minus column); negative values (blue) indicate lower error for the row method. Asterisks indicate two-sided Wilcoxon signed-rank tests, Bonferroni-corrected across the 10 method pairs separately for attitude and position ($*p < 0.05$, $**p < 0.01$, $***p < 0.001$, $****p < 0.0001$). Right: number of frames ($\log_{10}$) contributing to each comparison.

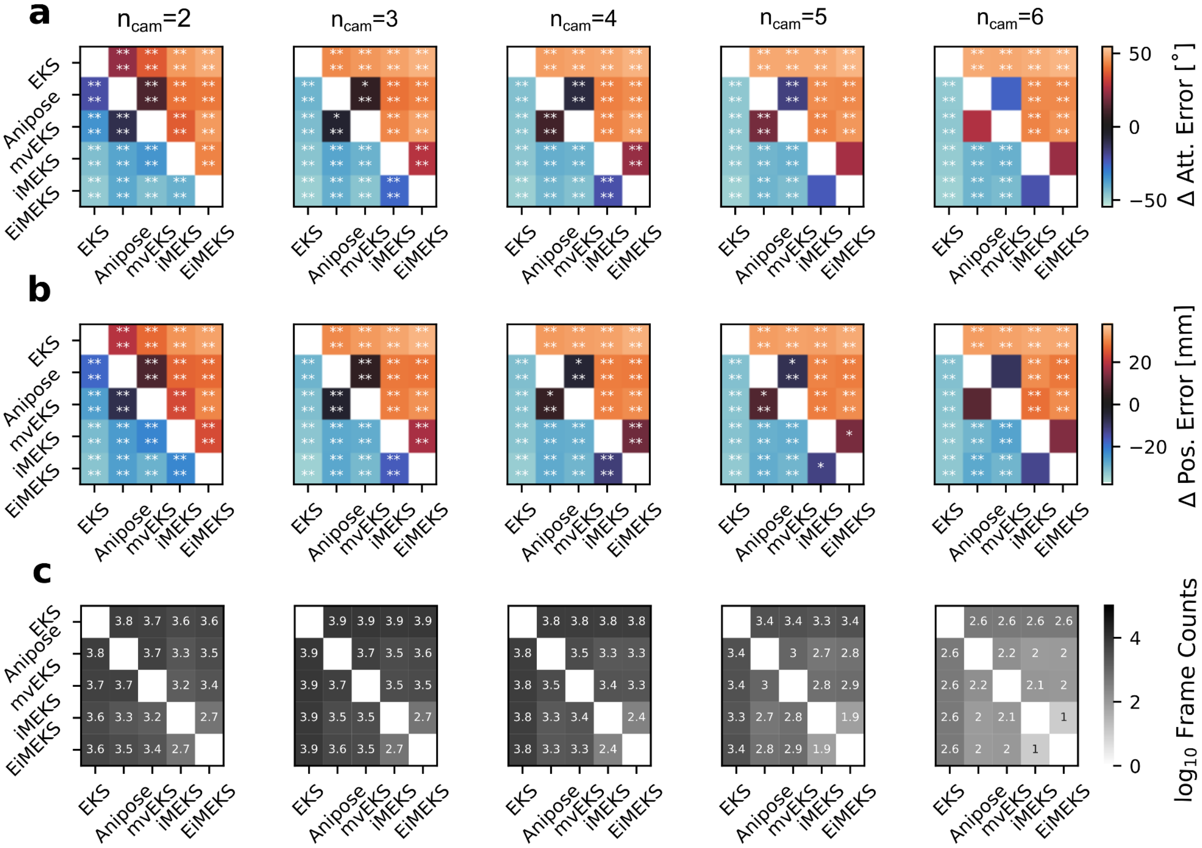


**Figure S3:Additional comparisons across camera counts for an example Rat 7M recording.** For each pair of methods, frames were selected in which their estimates differed by more than 30 mm in position or 45° in attitude. For pairs involving EiMEKS or iMEKS, only frames with confidence scores above 0.95 for those methods were considered. Within each camera subset, selected frames were required to be separated by more than 5 s, and frames were then pooled across subsets. Each method’s errors on these frames were computed relative to the mocap ground truth. **b, c,** Median paired difference in attitude (**a**) and position (**b**) error between the row and column methods; negative values (blue) indicate lower error for the row method. Asterisks indicate two-sided Wilcoxon signed-rank tests, Bonferroni-corrected across method pairs and camera counts, separately for attitude and position ($*p < 0.05$, $**p < 0.01$, $***p < 0.001$, $****p < 0.0001$). **c,** Number of frames ($\log_{10}$) contributing to each comparison. Because camera subsets of the same recording share time points, and often cameras, observations pooled across subsets are not fully independent, and p-values should be interpreted alongside the median differences.

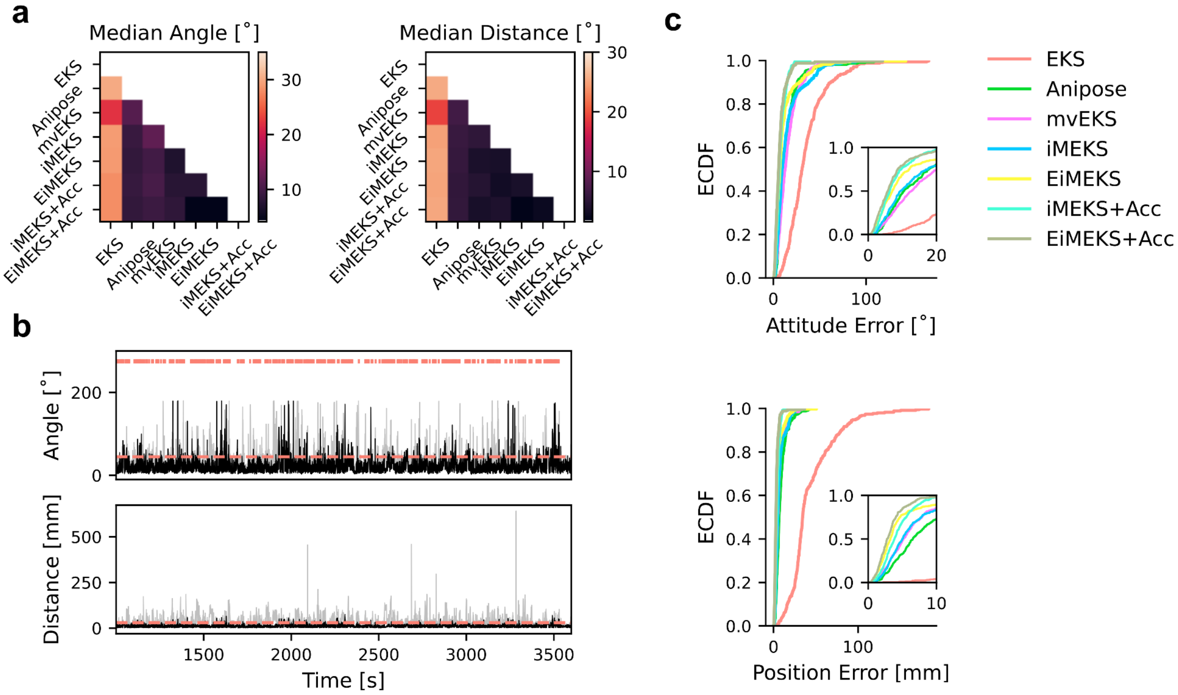


**Figure S4: Disagreement between methods and accuracy on manually labeled frames in the LED dataset.** **a**, Pose estimates were derived by EiMEKS variants and reference tools for two T-maze recordings and two open field recordings. (left) Each color-coded block represents the median angle between attitude estimates derived by a pair of algorithms as indicated by the row and column labels. (right) Similar plot showing the median distance between position estimates. The greatest disagreements are notably between EKS and all the other methods. **b**, Envelopes of pairwise attitude (top) and position disagreement (bottom) across algorithms over the duration of the example T-maze recording from Figure 3. Envelopes across all algorithm pairs (gray) and pairs excluding EKS (black) are shown. Excluding EKS reduces disagreements over the majority of the dataset. The red dashed lines indicate the thresholds used to identify frames with significant disagreement (distance: 30 mm; angles: 45˚). Red ticks on top mark unique frames for this dataset with significant disagreement that were used in **c**. Keypoints in these frames were manually labeled to acquire ground truth poses (see Methods). **c,** ECDFs of attitude (top) and position (bottom) errors on ground truth frames. Notice that EKS has the highest error for both attitude and position (Friedman test, attitude: $Q=986.194$, $p<0.0001$; position: $Q=1208.883$, $p<0.0001$; see Supplemental Table 2 for post-hoc Nemenyi test results).

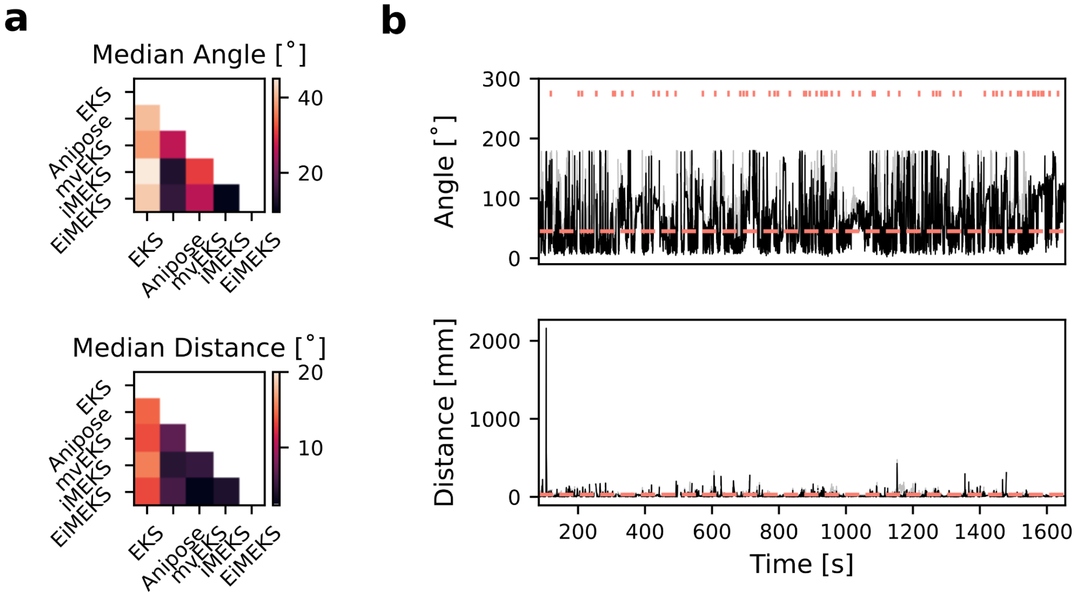


**Figure S5: Disagreement between methods in the degu dataset. a,** Matrices of median pairwise angle (top) and position (bottom) disagreements for all methods. Similarly to the marker-based datasets, EKS contributes the most disagreement. **b,** Maximum pairwise angle (top) and position (bottom) disagreement as a function of time for the example recording depicted in Figure 4. Envelopes over all comparisons are depicted in gray while the envelopes excluding EKS disagreements are shown in black. The red dashed lines indicate the thresholds used to identify frames with significant disagreement (distance: 30 mm; angles: 45˚). Red ticks on top mark unique frames for this recording with significant disagreement that were used for benchmarking. Note that in this dataset, despite EKS-driven disagreements remaining largest, there are many examples of frames with significant disagreements that are not strictly driven by poor EKS estimates.
